# A highly constrained and repeated motif mediates programmed DNA elimination in *Mesorhabditis* nematodes

**DOI:** 10.64898/2026.12.16.774489

**Authors:** Brice Letcher, Caroline Launay, Eva Wenger, Manuela Kieninger, Alix Lemoine, Lewis Stevens, Mireille Bétermier, Mark Blaxter, Laurent Duret, Marie Delattre

## Abstract

Somatic programmed DNA elimination (PDE), the systematic removal of parts of the genome during early embryogenesis, is convergently found across the tree of eukaryotes - including in animals. We have recently found it to be surprisingly widespread among free-living nematodes, where it occurs in three distinct clades. For two of these (*Oscheius*/*Auanema* and *Caenorhabditis*), recent genomic studies have identified motifs that specify the sites of chromosome breakage during PDE, and, intriguingly, these motifs are not conserved between the two groups. Here, we reveal that a third and distinct motif occurs in *Mesorhabditis*. Using genomics and functional approaches, we found that the *Mesorhabditis* motif is much more highly-constrained at the sequence level than in the other two groups. This enabled us to finely track its occurrence patterns in genomes, leading to two novel findings. First, the *Mesorhabditis* SFE is also found in many copies in the eliminated DNA, where it also induces cleavage; as a consequence, the eliminated DNA is extensively cleaved during PDE. This could provide a mechanistic basis for its loss during PDE, and may be a general property in nematodes. Second, the *Mesorhabditis* motif is more abundant than expected at random in genomes. This suggests that evolutionary forces have duplicated this motif in genomes. Overall, our discovery of a third and distinct motif implies that the PDE machinery has been extensively turned over, or been lost and gained multiple times, through the course of the ∼300 million years of evolution of these free-living nematodes on Earth.

**Significance Statement:** Some species eliminate part of the genome in their somatic cells, through chromosome breakage, though the significance and evolution of this process remain unclear. Here we find that in one clade of nematodes called *Mesorhabditis*, the sites of DNA cleavage during elimination are specified by a highly constrained and duplicated sequence motif. This motif is cleaved at the same location across cells and individuals, and it also induces extensive cleavage of the fragments destined for elimination. Across three distant clades of free-living nematodes, three distinct motifs have now been identified, suggesting the elimination machinery has undergone extensive turnover, or been gained several times independently, during the ∼300 million years of evolution of these animals on Earth.

## Introduction

Programmed DNA elimination (PDE), the systematic destruction of parts of a genome in specific cells and during specific life stages, occurs in a number of eukaryotic species (1). Following PDE, different cells of the same organism harbour different genomes. PDE takes multiple forms: in some species, germline cells eliminate entire chromosomes, or even entire chromosome complements during meiosis, biasing the transmission of genetic material from parents to offspring (2). In other species, somatic cells eliminate DNA during early embryogenesis, giving rise to distinct germline and somatic genomes (3). Somatic PDE can further be divided into elimination of entire chromosomes, as found in insects (4,5), hagfish (6), songbirds (7) and lampreys (8), and elimination of parts of chromosomes, as found in ciliates (9,10), copepod crustaceans (11) and nematodes (12–16). The latter, called somatic PDE by chromosome breakage (1), is the focus of this study.

Until recently, ciliates were the main tractable model to study PDE by chromosome breakage. Ciliates are single-celled eukaryotes that harbour two types of nuclei with distinct functions, which effectively function as a soma and a germline (17). Diploid, transcriptionally silent micronuclei act as the germline and participate in sexual reproduction. Shortly after sexual reproduction, a somatic, polyploid macronucleus is formed from a parental micronucleus, following elimination of two types of sequences. One is internal eliminated sequences (IESs), found throughout the micronuclear genome. After excision, the remaining broken ends are re-ligated by Non-homologous end joining (10,18,19). The other is large chromosome blocks, including all germline telomeric extremities and portions internal to chromosomes (20,21). Here, after fragmentation, free ends are repaired by *de novo* telomere addition. In ciliates, IES elimination has been precisely characterised at the genomic, mechanistic and evolutionary level, whereas fragmentation followed by telomere addition remains poorly characterised (17,20–23).

In nematodes, PDE was first identified in the horse parasite *Parascaris univalens* in the late 19th century (24), and this observation was later extended to other ascaridid parasites (25). These are all part of Spirurina, also called Clade III, in phylum Nematoda (26–28). By contrast, PDE was discovered recently in free-living species of nematodes, in the distantly related suborder Rhabditina (Clade V in Nematoda) (15,29,30). We recently showed using cytology that, within Rhabditina, somatic PDE is in fact widespread and occurs in three separate clades: (i) a clade comprising *Oscheius*, *Auanema*, and related genera, (ii) the genus *Caenorhabditis*, with presumed loss in most species, and (iii) a clade comprising *Mesorhabditis*, *Pelodera* and related genera (16). In nematodes, PDE occurs in young embryos, in parallel across all somatic blastomeres. All germline telomeres are systematically removed and, in most species, DNA is also eliminated from within chromosomes, resulting in chromosome fragmentation and thus an increased number of chromosomes in somatic cells (Fig. 1A). Newly formed somatic chromosome ends are healed by *de novo* telomere addition. So far, detailed genomic characterisation of PDE has been performed in ascaridids and the *Oscheius*/*Auanema* and *Caenorhabditis* clades in Rhabditina (13,15,29,31). These studies have revealed that nematodes do not eliminate IESs.

**Fig. 1.**
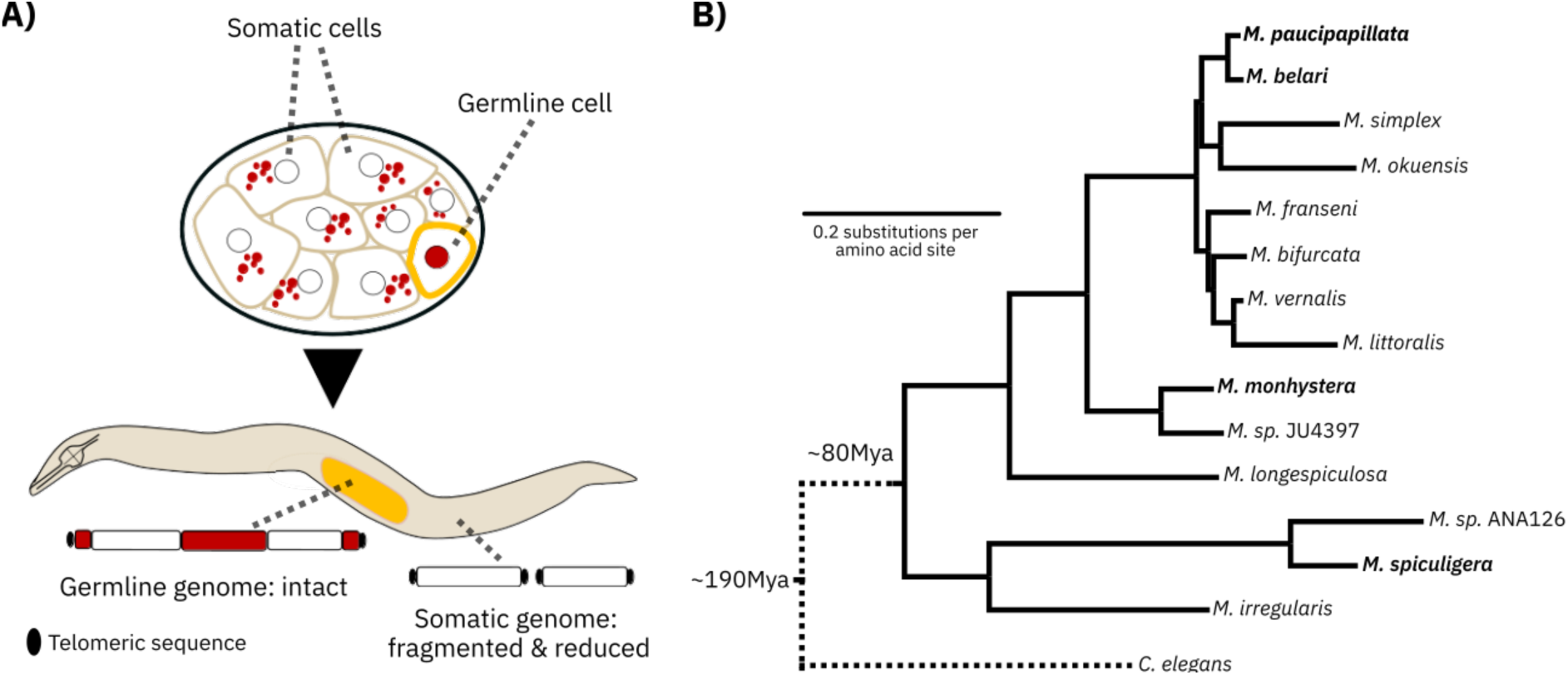
Programmed DNA elimination in *Mesorhabditis* nematodes: process and phylogeny. **A.** A nematode embryo is schematically represented, with germline-restricted DNA shown in red. This DNA is maintained in the single germline precursor cell, but is destroyed in somatic blastomeres. As a result, adults have intact germline chromosomes in the gonad - shown in yellow - and fragmented and reduced chromosomes in the soma. During PDE, all germline telomeres are destroyed, and *de novo* telomeres are synthesised at the ends of the newly-formed somatic chromosomes. **B.** Phylogeny of *Mesorhabditis* inferred using universally conserved nematode BUSCO genes found in assembled genomes for all the *Mesorhabditis* species shown. *C. elegans* was used as an outgroup. The four species in bold are those for which we generated high-quality assemblies, allowing analysing PDE in detail. For the remaining *Mesorhabditis* species, we produced lower-quality assemblies for the purpose of reconstructing the phylogeny (see Methods). Dates towards the base of the tree are based on a recent time-calibrated phylogeny of Nematoda Clade V (32).

In *O. tipulae* and the *Caenorhabditis* species that undergo PDE, the sites at which double-strand breaks are induced during PDE, that we call *breakpoint sites* in this study, are precise, occurring at the same base across cells and individuals. Conserved motifs are found associated with the breakpoint sites (15,29,33), but interestingly, these motifs, called sequences for elimination (SFE), have different sequences and structures. In *O. tipulae*, the SFE is 29 bp long, of which ∼12 bp are highly conserved between instances. The *O. tipulae* SFE is palindromic, and the site of cleavage is between the two halves of the palindrome (29,33). In *Caenorhabditis*, the SFE occurs between 27 and 34 bp upstream (within the retained, somatic sequence) of the breakpoint site. *Caenorhabditis* SFEs are variable between species: two species have a pair of ∼15 bp motifs, of which ∼6-8 bp are highly conserved, and the pair is separated by a variably-sized gap composed of variable nucleotides, while one species has a ∼24 bp motif, of which ∼12 are highly conserved, and with no gaps (15). In ascaridids, breakpoint sites are not precise but occur in 3-6 kb windows that lack sequence motifs or other identifiable sequence features (13).

These unexpected differences led us to explore the third clade in Rhabditina that performs PDE. We previously characterised PDE in the genus *Mesorhabditis* using cytology and preliminary, highly fragmented genome assemblies (16,30). We identified eliminated and retained sequences using genomics in two species, *M. belari* and *M. spiculigera*, and chromosome breakage through an increased number of somatic chromosomes, but our fragmented assemblies precluded searching for a motif occurring at the transition zone between retained and eliminated DNA (30).

Here we have sequenced and assembled the genomes of four species spanning the *Mesorhabditis* phylogeny (Fig. 1B) using highly accurate long read and chromatin conformation capture (Hi-C) data. Using these assemblies, we found that PDE breakpoint sites are precise to the base (i.e., they occur at the same location across cells and individuals), and we could characterise the nature of the double-strand breaks that are induced using a molecular biology assay. We found an SFE at breakpoint sites in *Mesorhabditis* that is distinct in sequence and structure from those found in *Oscheius*/*Auanema* and *Caenorhabditis*. It consists of two 8 bp reverse-complementary sequences that are each near-invariable, separated by a fixed number (63-65 bp) of variable nucleotides, with cleavage occurring near the middle of this gap. We could confirm that both properties are required for cleavage, using comparative genomics and functional approaches. The *Mesorhabditis* SFE is much more highly constrained than in the other two clades, with almost no unconstrained positions. Because of this, we could precisely map its occurrences in genomes. Surprisingly, we found that the SFE is much more abundant than expected at random in *Mesorhabditis* genomes, specifically in the eliminated compartment, suggesting it has been frequently duplicated, and/or been selected to be maintained, during its evolutionary history. These additional copies also induce cleavage during PDE, resulting in the eliminated DNA being fragmented many times. This ‘chopping-up’ process may represent a general property of PDE in free-living nematodes. More broadly, the identification of three highly distinct SFEs in Rhabditina suggests the PDE machinery has undergone extensive turnover, or been gained and lost multiple times, during the ∼300 My evolution of this clade.

## Results

### Genome assemblies and identification of elimination junctions in *Mesorhabditis*

We previously established a collection of *Mesorhabditis* species (34) and reconstructed a phylogeny of this genus (35) (Fig. 1). We found PDE using cytology in *M. belari*, *M. simplex*, *M. monhystera*, *M. longespiculosa,* and *M. spiculigera* (16), and using genomics in *M. belari* and *M. spiculigera* (30), suggesting PDE was present in the last common ancestor of *Mesorhabditis.* However, the lack of high-quality genomes has prevented detailed analyses of the genomic features of PDE in this genus.

To address this, we sequenced the genomes of four species of *Mesorhabditis* (*M. belari* JU2817, *M. paucipapillata* JU3003, *M. monhystera* JU2855, and *M. spiculigera* AF72), spanning the diversity of the genus, using PacBio HiFi long-read and Hi-C technologies. To facilitate assembly of the germline genome, we used adult-enriched cultures of nematodes to increase the ratio of germline to somatic cells. We generated highly contiguous and complete assemblies, with scaffold N50s > 6 Mb and BUSCO scores > 80% for all genomes (Table 1). However, likely due to the highly repetitive nature of the eliminated DNA (30), we were unable to reconstruct complete germline chromosomes. Nonetheless, across all four species between 72-88% of the genome was assembled in scaffolds >1 Mb.

**Table 1.** Summary statistics for the five assembled genomes in this study.

|  | ***M. belari* (JU2817)** | ***M. belari* (JU3154)** | ***M. paucipapillata* (JU3003)** | ***M. monhystera* (JU2855)** | ***M. spiculigera* (AF72)** |
|---|---|---|---|---|---|
| Assembly span (#scaffolds) | 241 Mbp (454) | 301Mbp (625) | 218Mbp (594) | 211 Mbp (441) | 147 Mbp (275) |
| Assembly N50 | 6.81 Mbp | 7.60 Mbp | 6.49 Mbp | 10.20 Mbp | 10.88 Mbp |
| %BUSCO genes found (%single-copy, %duplicated) | 83.6 (77.8, 5.8) | 83.6 (68.1, 15.5) | 84.1 (72.5, 11.7) | 84.1 (79.9, 4.2) | 81.1 (62.2, 16.9) |
| % genome RETAINED; ELIMINATED; UNCLEAR | 62.6%;<br>35.0%;<br>2.4% | 51.8%;<br>37.3%;<br>10.9% | 70.7%;<br>22.1%;<br>7.2% | 76.4%;<br>22.0%;<br>1.6% | 78.3%;<br>18.5%;<br>3.2% |
| Mean aligned read coverage RETAINED; ELIMINATED | 109;<br>9 | 168;<br>14 | 297;<br>16 | 250;<br>8 | 123;<br>23 |

In many cases, the largest scaffolds spanned the locations of PDE breakpoint sites. We call these elimination junctions, as they form the junctions between retained and eliminated genome compartments (Fig. 2A). We detected these using delfies (36), which flags locations where portions of aligned reads containing telomeric repeats fail to align to a genome assembly. When associated with sharp drops in coverage (i.e. due to entering a germline-restricted portion of the genome) these locations are candidates for elimination junctions, whereby double-strand breaks occur, followed by repair by *de novo* telomere synthesis (Fig. 2A; Fig. S1). To validate candidate junctions, we used a PCR-based approach, called ‘head-body PCR’, that distinguishes eliminated and retained fragments by targeting dissected somatic and germline tissues (see Methods). We validated 7/7 tested junctions in *M. belari* and 3/3 tested junctions in *M. spiculigera* (Fig. S2). This suggests our bioinformatic approach detects true elimination junctions. We manually curated the remaining junctions, applying minimum coverage and quality thresholds (see Methods).

**Fig. 2:**
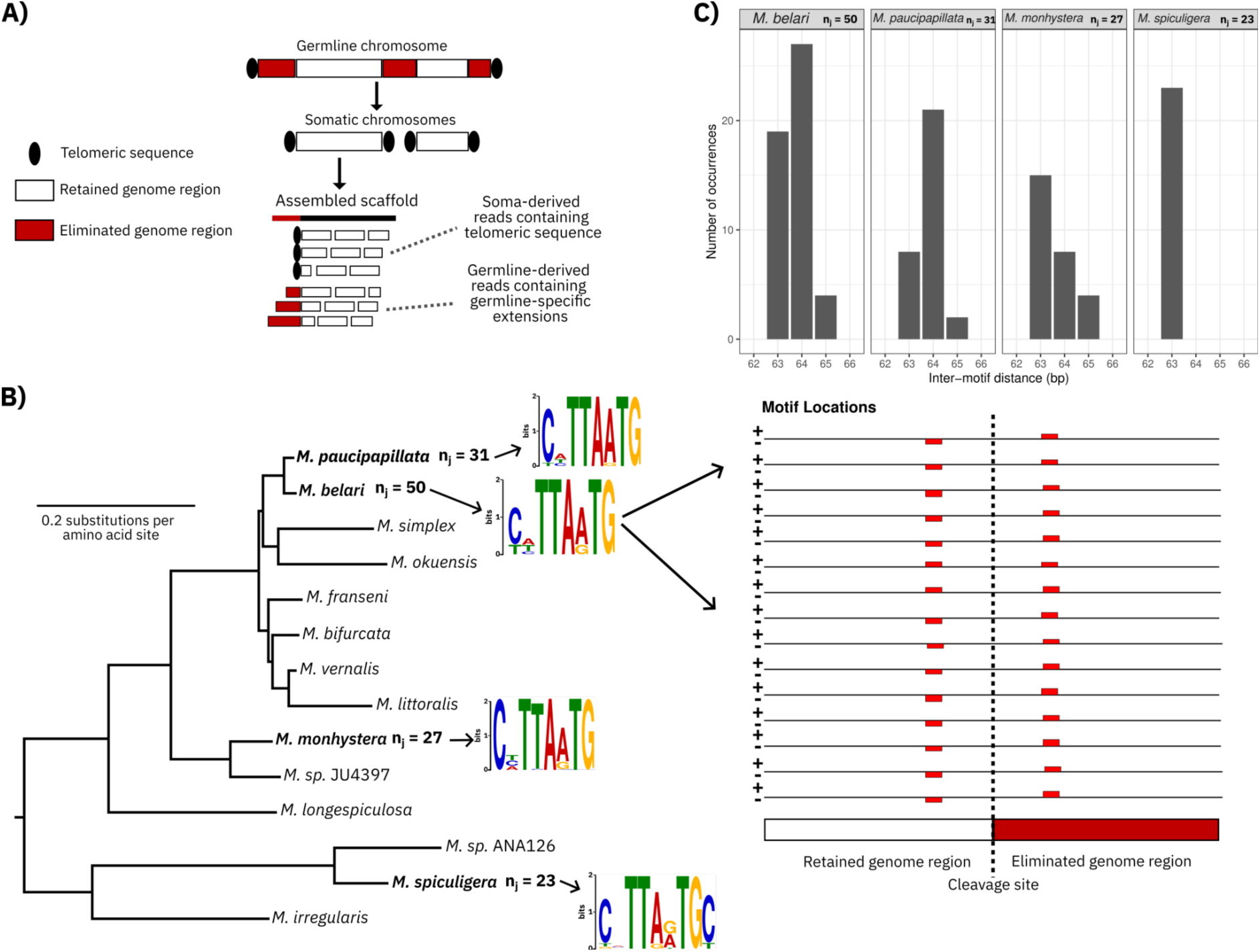
Breakpoint and motif identification at elimination junctions. **A.** Genomic detection of elimination breakpoints. A complete germline chromosome is shown above a fragmented and reduced somatic chromosome. Eliminated sequence illustrated in red and telomeric sequence with circles.The broken extremities of somatic chromosomes are healed by *de novo* telomere synthesis. Below, an assembled germline scaffold is illustrated, positioned above aligned reads coming from both germline and somatic cells. The reads that stop aligning at the red sequence and contain soft-clipped telomeres from this junction come from somatic chromosomes. Our tool delfies detects these positions and flags them as putative elimination breakpoints (36). We call these positions *elimination junctions*. **B.** Motifs occurring at elimination junctions. For each of the four species highlighted in bold on the phylogeny, 200bp of sequence around each elimination junction was extracted and provided to MEME for motif detection. A single motif systematically occurs at junctions, whose logo is shown for each of the four species. For each species, the number of detected elimination junctions n_j_ is shown. These were validated either experimentally or by manual inspection (see Fig. S2 and Methods). To the right, the occurrences of the *M. belari* motif for a subset of its junctions are shown (for all occurrences in all species, see data availability section). The motif occurs twice per junction, once on each DNA strand (shown as ‘+’ and ‘-’ occurrences on each horizontal line), and the two occurrences are separated by a fixed distance. Cleavage occurs between the two motifs (shown as a dotted line), leaving one motif in the retained region, while the other motif is eliminated during PDE. **C.** Counts (y-axis) of the observed distances between the two motif occurrences (x-axis, in bp). For each species, the number of junctions n_j_ is shown. The two motifs are systematically separated by 63-65 bp across all elimination junctions.

In total, we identified 50 junctions in *M. belari*, 31 in *M. paucipapillata* and 27 in *M. monhystera*, all of which have 10 germline chromosomes, and 23 junctions in *M. spiculigera*, which has 6 germline chromosomes. We know from cytological observations that all germline telomeres are eliminated during PDE (16,30). From a simple mathematical relationship between the number of junctions, the number of germline chromosomes and the number of somatic chromosomes (see Methods), we estimated the minimal number of somatic chromosomes to be 22 in *M. belari*, 13 in *M. paucipapillata*, 14 in *M. monhystera,* and 10 in *M. spiculigera*. Thus, in all four species, all germline telomeres are eliminated during PDE, plus at least some internal chromosome blocks, leading to an increased number of chromosomes in the soma.

Elimination junctions in *Mesorhabditis* are extremely precise. Across all junctions, almost all breakpoint-supporting reads occur at exactly the same exact position in the genome (Fig. S3). Given that the reads come from many different individuals, in each of which PDE has occurred independently in five somatic precursor cells (30), our results indicate that chromosomes are broken and repaired at near-identical positions. These results are in line with observations in *Oscheius* (33) and *Caenorhabditis* (15), where breakpoint sites are similarly precise, and contrast with observations in the parasitic ascaridid nematodes, where telomere addition occurs variably along broad regions of 3-6 kb (13,37). Interestingly, we also found that neo-telomere addition in *Mesorhabditis* occurs with a strong preference for completing the motif ‘GGCTTA’ in this specific nucleotide order - i.e., not ‘TTAGGC’ or any other permutation of the telomeric repeat - and using just 0 or 1 nucleotide base as a primer for neo-telomere addition (Fig. S4). Data in the parasitic nematode *Ascaris* also suggests a single nucleotide is enough to prime neo-telomere addition during PDE (37).

Using the location of junctions, plus model-fitted differences in read coverage between retained DNA (sequenced in both germline and somatic cells) and eliminated DNA (sequenced in germline cells only), we classified the scaffolds in our genome assemblies into retained and eliminated compartments (see Methods). Across our four species, we could confidently classify between 93% and 98% of the genome, and we found between 18.5% (*M. spiculigera*) and 35% (*M. belari*) is eliminated during PDE (Table 1).

### A highly-conserved motif occurs at elimination junctions

To determine whether conserved sequence motifs exist at the elimination junctions, we extracted the genomic sequences surrounding elimination junctions and performed motif detection using MEME (38). For each species, we found a motif that occurs twice per junction: once before the breakpoint site, on one strand, and once after the breakpoint site, on the other strand. No motifs were detected at the exact site of DNA breakpoints. The motif is 8 bp long, and its sequence is conserved between *M. belari*, *M. paucipapillata*, *M. monhystera* (Fig. 2B). The same motif is also found in *M. spiculigera* but one additional base is also conserved making the *M. spiculigera* motif 9 bp long. In all cases, the second position of the motif is highly degenerate: any nucleotide can be found at this position, although we noticed a ‘G’ was less frequent (Fig. S5). Intriguingly, the two occurrences of the 8 bp motif are regularly spaced (Fig. 2B, right-hand part). Across all junctions, the distance is always between 63 and 65bp (Fig. 2C). In *M. spiculigera*, the motifs always occur exactly 63 bp away from each other (Fig. 2C). Using multiple-sequence alignments of the sequences at junctions, we verified that no sequence constraint is observed besides the two motifs (Fig. S6). In all species, we found that cleavage did not occur precisely in the middle of the SFE but at 35-37 bp from the 8 bp motifs; we return to this later.

### Sequence constraints of the *Mesorhabditis* motif at junctions

The sequence patterns found at junctions in the four species of *Mesorhabditis* are strikingly similar: two 8 bp consensus motifs ‘C.TTAATG’, separated by 63-65 bp and occurring in opposite orientation on each strand. As a consequence, on a given strand, the two motifs are reverse-complementary (Fig. 3A). We summarise them into what we call the *Mesorhabditis* consensus sequence for elimination (SFE), for consistency with the term used to describe motifs at breakpoint sites in the *Oscheius, Auanema* and *Caenorhabditis* species (15,29,31). Importantly, though, we note that the SFEs from these three groups possess entirely different sequences.

**Fig. 3.**
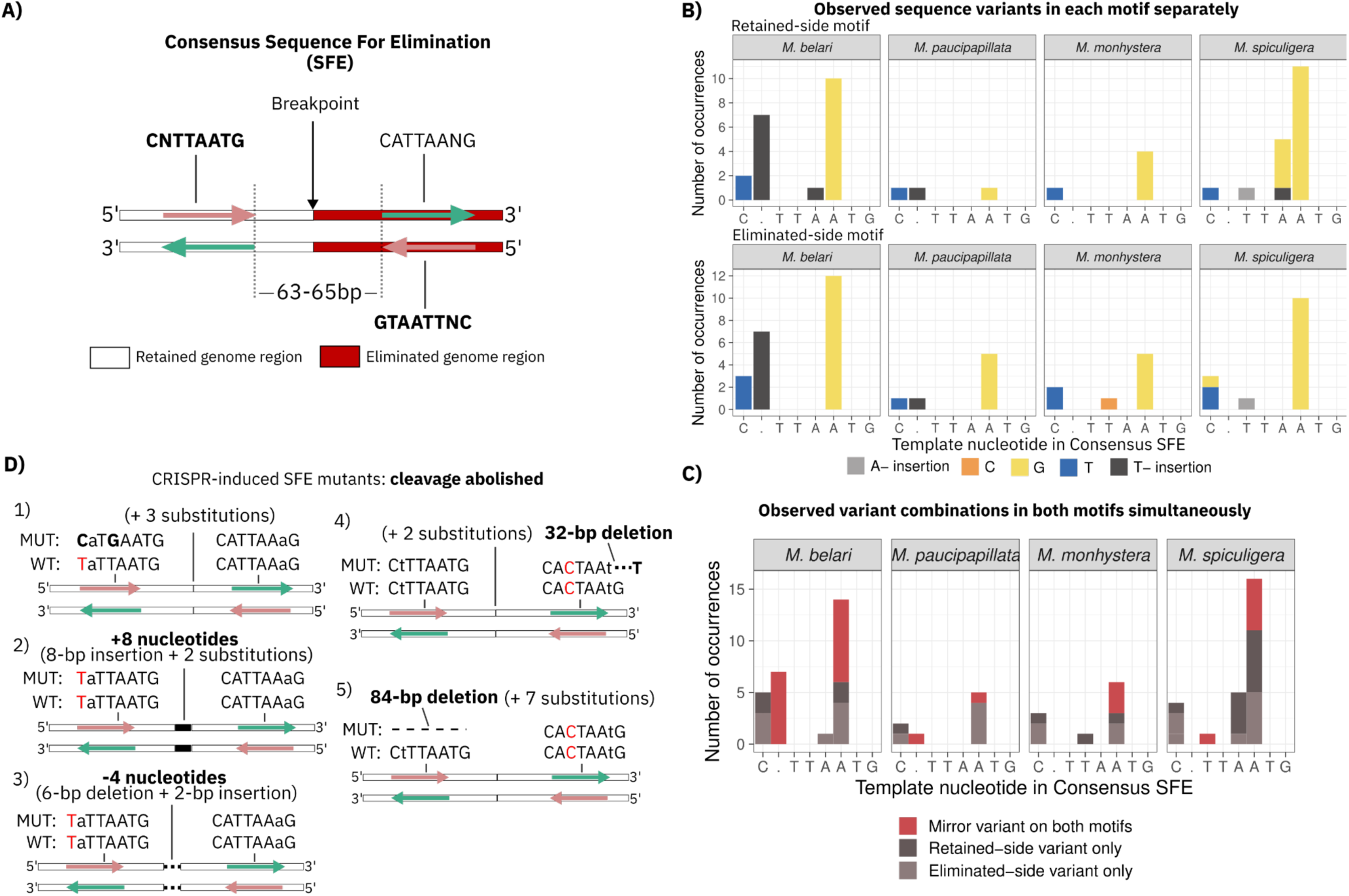
The consensus SFE is highly-constrained in *Mesorhabditis*. **A.** Structure of the *Mesorhabditis* consensus sequence for elimination (SFE). The same 8 bp motif occurs on two different strands and shown in bold; nucleotides shown are the most frequently observed at junctions (Fig. 2B), with ‘N’ meaning any nucleotide can occur. Note that the cut does not occur exactly in the middle of the 63-65bp, but in a staggered manner (see section on geometry of the double-strand breaks). **B.** Observed variants in the conserved motifs at junctions, expressed compared to the consensus SFE 8 bp motif (x-axis), and in ‘mirror’ form. The number of junctions n_j_ is shown in each species’ panel. **C.** Test for whether the same variants occur on the two 8 bp motifs. For each species, and across all elimination junctions, at each position, the number of times (y-axis) the same variant was observed in the two 8 bp motifs was recorded (red bars), versus whether it only occurred on the retained or eliminated-side motifs (light and dark grey bars). The same ‘mirror’ variants are defined by taking the same sequence on the two strands, shown in bold in panel **A**. **D.** CRISPR-induced mutations in *M. belari* SFEs. WT: wild-type SFE sequence. Pre-existing variants present in the targeted SFE sequence compared to the consensus SFE are shown in red. MUT: mutant line. Mutations introduced by CRISPR are shown in bold. The nucleotide at the degenerate motif position is shown in lowercase. Mutants 1, 2 and 3 were on one targeted junction SFE, and mutants 4 and 5 on a different junction SFE (see Methods). For all five mutants, elimination was abolished at the targeted junction. In addition to mutant 3, we also obtained an additional mutant line with a 10 bp deletion in between the two motifs, in which mutation was also abolished (see Table S2).

We found that the *Mesorhabditis* consensus SFE occurs with zero sequence variation in either of the two motifs in 64% (*M. belari*), 77% (*M. paucipapillata*), 63% (*M. monhystera*) and 17% (*M. spiculigera*) of sites associated with elimination junctions. In the others, one or more single-nucleotide variants (substitutions or insertions/deletions) are found. To analyse these, we measured all single-nucleotide variants occurring on the retained-side motif versus the eliminated-side motifs, comparing both to the consensus ‘C.TTAATG’. This enabled us to ask whether the same variants occur on the two motifs: we call these ‘mirror’ variants as they would maintain strict reverse complementarity between the two motifs on a given strand (see Fig. S7). We note that at the degenerate position, reverse complementarity is not maintained (Fig. S5).

For all species, we found that motif variants are concentrated at specific positions only, and only towards specific nucleotides (Fig. 3B). The same variants are largely observed on the two motifs - except for an ‘A>G’ substitution at position 5 in *M. spiculigera*, which appears to be found in the retained side motif only (Fig. 3B). Some of the tolerated variants are conserved across all four species: a ‘C>T’ substitution at position 1, and a ‘A>G’ substitution at position 6, on both the retained and eliminated sides. By contrast, a few species-specific variants are also found: a ‘T’ insertion at position 2 is tolerated in *M. belari* and *M. paucipapillata*, but not observed in the other two species, and a ‘A>G’ substitution at position 5 is only observed in *M. spiculigera*.

Importantly, the same variants do not necessarily co-occur on a given elimination junction: for example, the ‘C>T’ substitution at position 1 is never found on both motifs of a given junction, while the ‘A>G’ substitution at position 5 sometimes is, and sometimes is not (Fig. 3C). Our results thus strongly suggest that the two 8 bp motifs tolerate the same, sparse and specific variants at elimination junctions, and that they tolerate these variants independently. Maintaining strict reverse-complementarity at these positions thus does not appear to be required for cleavage.

### CRISPR mutation of SFE sequences ablates elimination

We next tested our observations experimentally by performing CRISPR on two different junction SFEs in *M. belari* in order to obtain mutated SFEs (Table S2). We could only perform CRISPR knock-out, not knock-in, which meant that we could not choose which mutations to introduce. We nonetheless obtained three interesting categories of mutations: (i) Two substitutions in one of the two motifs; (ii) Partial or complete deletion of one of the two motifs; and (iii) Insertion of 8 nucleotides, and deletion of 4 nucleotides, in between the two motifs, with no mutations in the motifs (Fig. 3D). The insertion and deletion mutants take the inter-motif distance above and below the observed 63-65 bp at junctions. Note we also obtained an additional deletion mutant with 10 fewer nucleotides in between the two motifs, not shown in Fig. 3D (see Table S2). Using tissue-specific PCR amplification of the breakpoint region, as described above, we found that all these mutations prevented chromosome breakage at these sites, with one exception. In the mutant line with two substitutions in one of the two motifs (mutant 1 in Fig. 3D), we found that in 20/25 tested animals, the junction was no longer cleaved, while in 5/25, it was still cleaved (Fig. 3D and Fig. S8). One of the substitutions, a ‘T>C’ at the first position in the motif, brought the motif back towards the consensus sequence, while the other, a ‘T>G’ at position 4, is never found at junctions. The ‘T>G’ substitution at position 4 thus likely abolishes cleavage in 80% of animals, but does not completely abolish cleavage. Altogether, our experimental results confirm that a single motif is not sufficient to induce cleavage, and that the sequence of the 8 bp motifs, as well as the distance between them constitute strong constraints for chromosome breakage.

### Geometry of the double-strand breaks induced during PDE

Reads indicative of PDE breakpoint sites, which we call breakpoint-supporting reads, are mostly found on the retained side of the consensus SFE. These reads originated from chromosomes in somatic cells, which are found abundantly in mature adults (Fig. 2A). In rare cases, we also found breakpoint-supporting reads on the eliminated side of junctions. These reads come from fragments that are in the process of being eliminated and are only present in young embryos between the ∼5 and ∼32-cell stages (30). To capture these signals, we had enriched our sequenced population with young, eliminating embryos for *M. monhystera*, and we additionally sequenced another strain of *M. belari*, JU3154, also enriching for young embryos (see Methods).

We found a total of 8 junctions with at least two breakpoint-supporting reads on the eliminated side, most of which were from *M. belari* JU3154. Intriguingly, at these junctions, reads coming from retained and eliminated fragments always shared a 5-7 bp sequence present in the retained genome. This is illustrated schematically for one junction in Fig. 4A, with reads coming from retained and eliminated fragments sharing the sequence in blue. This small segment was variable in sequence (Fig. 4B), consistent with the lack of sequence constraint between the two conserved SFE motifs (Fig. S6). To investigate this, we measured the distance between the retained-side motif and neo-telomere addition on the retained fragment, and between the eliminated-side motif and neo-telomere addition on the eliminated side. We found these two distances were conserved and near-identical, at 35 to 37 bp (Fig. 4B). We confirmed this on the retained side by examining all junctions and found the distance was systematically 35-37 bp, with a clear major peak at 35 bp (Fig. S9). As this distance is greater than half the size of the gap (∼32 bp), this could explain why reads from retained and eliminated fragments share some sequence.

**Fig. 4:**
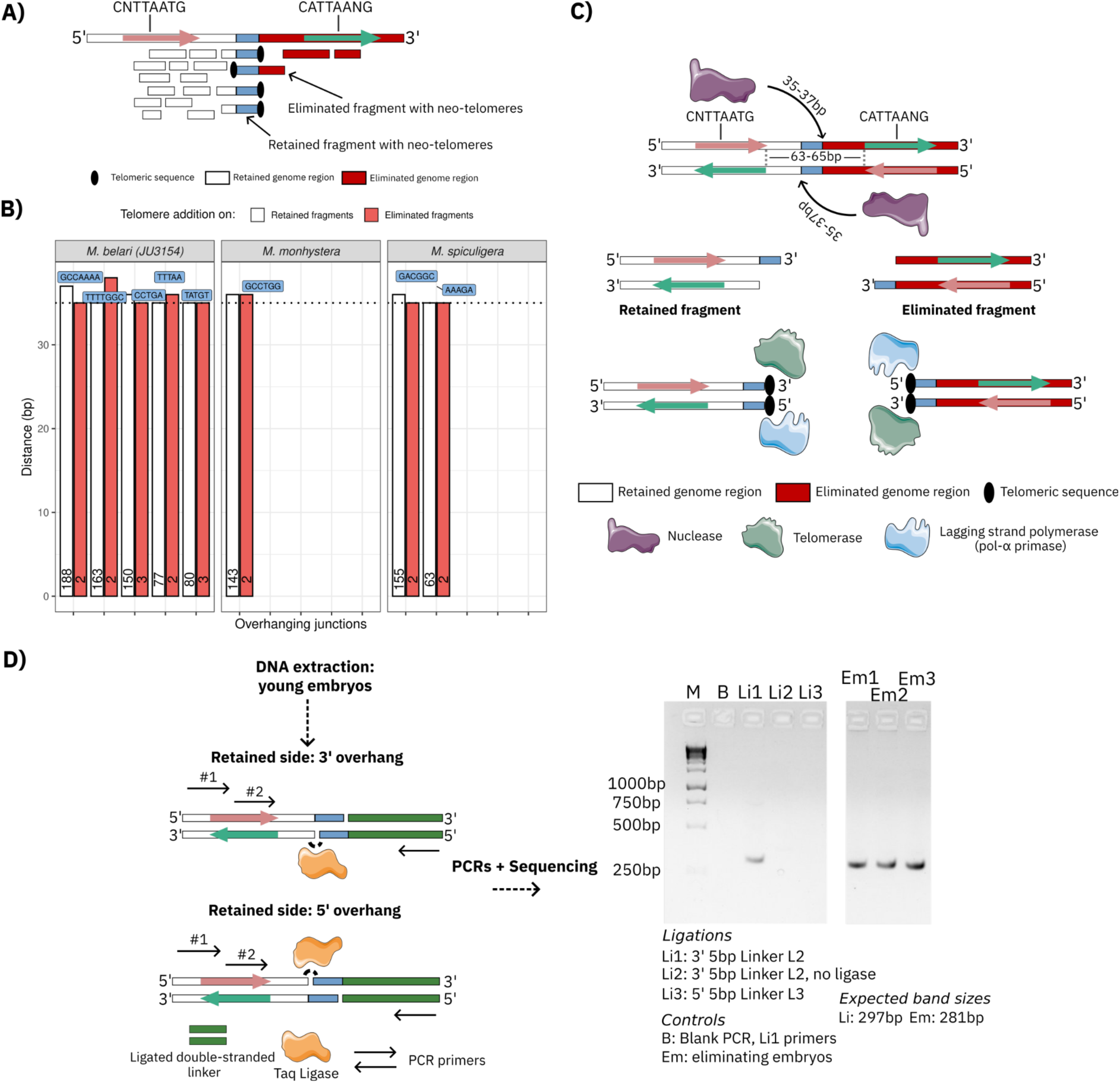
Telomere addition patterns at junctions and validation of a model for double-strand break induction and repair during PDE. **A.** Schematic illustration of an elimination junction with both retained and eliminated fragments. The assembled genome is shown on top, with the two conserved motifs. Below, aligned reads are shown. An eliminated fragment with neo-telomeres, and a retained fragment with neo-telomeres, are indicated. The latter are more frequently observed, as they are found in mature somatic cells, while the former are only sequenced in eliminating embryos. A shared sequence between these two types of fragments is observed, illustrated in blue. **B.** Analysis of all 8 junctions where we observed both retained and overlapping fragments, referred to as overhanging junctions. For each, we show the overlapping sequence between the retained and eliminated fragments (blue boxes), the distance between the retained-side motif and the site of neo-telomere addition on retained fragment (white bars), and the distance between the eliminated-side motif and the site of neo-telomere addition on the eliminated fragment (red bars). Numbers in each bar indicate the number of breakpoint-supporting reads; a minimum of two reads was required. **C.** Model for double-strand break (DSB) induction and healing by neo-telomere formation. A ∼5 bp, 3’ overhang is produced by symmetric action of two nucleases bound to the same motif - on two different strands, as the motifs occur in reverse-complementary orientation. Following DSB induction, breaks are repaired by telomerase for the 3’ strand, and a lagging strand polymerase on the 5’ strand, for both the retained and eliminated free ends. **D.** LMPCR results for a targeted elimination junction in *M. belari*. From DNA of synchronised young embryos, in which PDE is occurring, a double-stranded linker complementary to either a 5 bp, 3’ overhang, or a 5 bp, 5’ overhang was introduced, and ligated with Taq ligase. Two rounds of nested PCR were then performed. On the right, results for the nested PCR are shown. M: size marker, with expected band sizes below. Only the Li1 condition, with a linker ligation targeting the 5 bp, 3’ overhang, amplified, with a band at the expected size of 297 bp. This product was specific as no band was observed in the absence of Taq ligase. B: blank PCR, with no template DNA, to control for contaminant DNA. Em: control PCR for eliminating embryos, performed on each ligation in parallel (see methods for details). Sanger sequencing of the Li1 product produced the expected sequence.

The existence of this shared sequence and of symmetric distances between the two motifs and where neo-telomeres are added suggest a model for double-strand break induction during PDE (Fig. 4C). First, given the conserved distances, we hypothesise that the same protein, or protein complex, recognises the same motif on either side, and makes a single-stranded cut at the same distance from this motif. Second, given the shared sequence between the retained and eliminated fragments, we hypothesise the nucleases produce a ∼5 bp overhang: after repair by neo-telomere synthesis on each side, this leads to a shared sequence at the two extremities of the double-strand breaks produced during PDE (Fig. 4C). Double-strand breaks (DSBs) can be blunt, where both strands are cleaved at the same location, or ‘sticky’, where the two strands are cleaved at different locations, leading to overhangs. These overhangs can be 3’ or 5’ oriented. We further hypothesised that a 3’ overhang is produced during PDE, as telomerase natively extends the 3’ strand of telomeric DNA (39).

To test this model, we probed the breakpoint geometry produced *in vivo* using ligation-mediated PCR (LMPCR). LMPCR enables determining the geometry of DSBs - i.e. the size and orientation of any overhangs - by introducing a double-stranded linker complementary to a targeted DSB, ligating the linker with a ligase, and amplifying the signal using PCR. This approach was previously used to characterise the DSBs produced during PDE in a variety of ciliates (40–42), but had not previously been used in nematodes. We targeted one junction SFE in *M. belari* with a predicted 5 bp, ‘CCTGA’ overlap between retained and eliminated telomere addition sites (Fig. 4B). We were able to amplify this intermediate on the retained side (Fig. 4D; controls plus an additional replicate are shown in Fig. S10 and Fig. S11), suggesting 5 bp, 3’ overhanging DSBs are produced during PDE in *Mesorhabditis*. We also tested, but could not amplify, the opposite orientation, i.e. a 5 bp 5’ overhang (Fig. 4D); however, more replicates will be needed to definitively rule out its existence.

### The SFE is highly duplicated in *Mesorhabditis* genomes

Given the strong sequence constraints of the *Mesorhabditis* SFE, we asked whether the consensus SFE also occurs beyond elimination junctions, and whether these occurrences also induce double-strand breaks followed by neo-telomere addition - i.e., are PDE breakpoint sites. We scanned *Mesorhabditis* genomes for occurrences of the consensus SFE, with either zero substitutions compared to the consensus in the two conserved motifs, or exactly one substitution in one of the two conserved motifs. For each copy, we also recorded the number of breakpoint-supporting reads it contains, using delfies (36).

#### The eliminated compartment is further fragmented during PDE

We found many perfect (zero substitution) occurrences outside of junctions, but they were all located in the eliminated compartment. For example, in the *M. belari* JU2817 genome, outside of the 32 perfect occurrences of the consensus SFE at junctions, 96 perfect occurrences are found, all in the eliminated compartment (Fig. 5A). To test whether these copies are also cleaved during PDE, we looked for breakpoint-supporting reads at these locations. These reads are expected to be rare because they can only be captured in young embryos, prior to being eliminated. We found that the fraction of all perfect consensus SFE copies with at least one breakpoint-supporting read was 9-18% in *M. belari* JU2817, *M. paucipapillata* and *M. spiculigera*. Interestingly, in our two most embryo-enriched samples, *M. belari* JU3154 and *M. monhystera*, it rose to 48-58% (Fig. S12). In all cases, the mean number of breakpoint-supporting reads per SFE copy was around 1, even in the most embryo-enriched samples, confirming they are hard to capture (Fig. 5A and Fig. S12). Our results suggest that all perfect copies of the consensus SFE are cleaved during PDE.

**Fig. 5.**
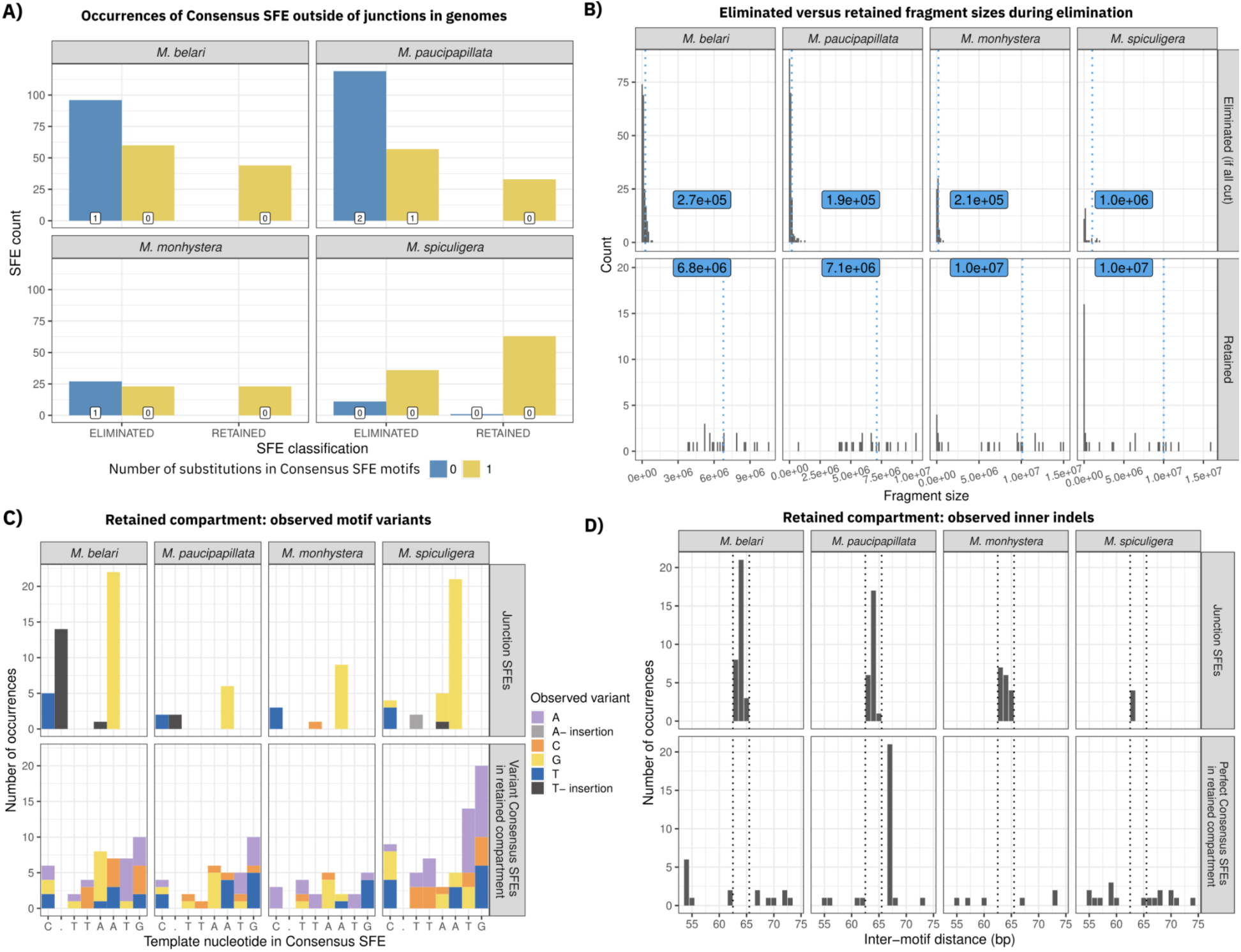
The consensus SFE occurs outside of elimination junctions, with different functional properties. **A.** Occurrences of perfect and substituted consensus SFE copies in genomes outside of elimination junctions. The y-axis shows SFE counts, broken into eliminated and retained compartments (x-axis) and coloured by substitutional status: 0 for perfect occurrences of the consensus SFE, 1 for occurrences with exactly one substitution in one of the two conserved motifs. The boxed text at the base of each bar shows the mean number of breakpoint-supporting reads across all SFEs in that category. Perfect occurrences of the consensus SFE are only found at junctions and in the eliminated compartment, and have breakpoint support, while occurrences with one substitution are also found in the retained compartment, but with no breakpoint support. **B.** For each genome (vertical panels), histograms show the frequency (y-axis) of fragments at a given size (x-axis). The upper panels show the size distributions of eliminated fragments, assuming all perfect SFE copies are cleaved, and the lower horizontal panels show the size distributions for the retained fragments, i.e. the somatic chromosomes. Text in the blue boxes show the N50 fragment size in bp. **C.** Single-substitutions observed in the consensus SFE copies in the retained compartment (lower panel). These are aligned against the ones found at junctions, previously shown in Fig. 3B. The consensus nucleotide is shown on the x-axis, substitution counts on the y-axis, and bars are coloured by observed substitution. Across all four species, almost all possible substitutions are observed. None of these copies are cleaved during PDE (Fig. S16). **D.** Perfect occurrences of the two consensus SFE 8 bp reverse-complementary motifs were searched for in the retained compartment, and the inter-motif distance recorded. For each distance between -10 and +10 bp compared to 64 bp (x-axis), the number of occurrences (y-axis) is shown. These are aligned against the distances found at junctions, previously shown in Fig. 2C.

We note that in *M. spiculigera*, one perfect copy also occurs in the retained genome (Fig. 5A). This copy does not possess the *M. spiculigera*-specific terminal G/C nucleotide that occurs at junctions (Fig. 2B), and has no breakpoint support (i.e., no reads with telomeric softclips identified by delfies). This is consistent with this extra nucleotide being required for PDE in *M. spiculigera*.

We validated cleavage at one of the copies experimentally using our head-body PCR approach described previously. One of the elimination junctions inactivated by CRISPR (mutant 5 shown in Fig. 3D) has a perfect consensus SFE copy ∼72 kb upstream, in the eliminated compartment. We confirmed that this SFE became the new elimination junction in the CRISPR mutant line, in place of the mutated junction, using head-body PCR (Fig. S13). The other junction we inactivated by CRISPR has a SFE copy ∼19 kb upstream in the eliminated compartment, but this copy bears a substitution in its motifs that was only found in inactive SFEs and not at junctions (see below). Consistent with this substitution preventing cleavage during PDE, we found that cleavage did not occur at the upstream SFE, in 2/2 tested mutant lines (mutants 1 and 2 in Fig. 5D). These results mirror those in the related nematode *Oscheius*, where alternative SFEs in the eliminated compartment were also found to be used as new junctions following CRISPR (29).

Our results thus suggest that eliminated fragments undergo further fragmentation by the PDE machinery. To check how small these fragments are, we computed the distribution of sizes of the eliminated fragments under the assumption that all perfect SFE copies (i.e. with no substitutions in the motifs) are cleaved, and compared it with the distribution of sizes of retained fragments. We focused on the N50 size, a summary statistic that gives high weight to large fragments, and found it was ∼10-fold smaller than the retained fragments, at 200 kb - 1Mb compared to 6-10 Mb (Fig. 5B; we also compared medians, in Fig. S14). The size distributions have some overlap however, especially in *M. monhystera* and *M. spiculigera* (Fig. 5B), where some retained fragments are particularly small and likely correspond to imperfectly assembled somatic chromosomes. In 3 out of 5 of our genomes (*M. belari*, *M. paucipapillata*, *M. monhystera*), we also found evidence that the perfect consensus SFEs were not distributed at random in the eliminated compartments, but in a way that minimises the N50 (permutation tests, p-value ≤ 0.05); however, this was not the case in the remaining 2 genomes (Fig. S15).

Altogether our results show that perfect SFEs are found in many copies in the eliminated regions, in addition to the junctions, and that they are also cleaved and healed with telomeres during PDE in *Mesorhabditis*. Hence, the eliminated DNA is fragmented into many pieces before being eliminated in somatic cells. We note here that our measured N50 size of the eliminated fragments is likely a conservative estimate (i.e. is overestimated), as we did not include in this analysis SFE copies in the eliminated compartment possessing substitutions in the motifs that are found tolerated at junctions, due to uncertainty as to whether these copies are always cleaved (see below).

#### Almost all possible substitutions are found in SFEs in the retained compartment

In contrast to perfect copies of the consensus SFE that are restricted to junctions and to the eliminated compartment, SFE copies with exactly one substitution in either of the two motifs are present in both the retained and eliminated compartments (Fig. 5A). In marked contrast with the perfect copies in the eliminated compartments, none of the substituted SFE copies had any breakpoint support in the retained compartment: the mean support was 0 (Fig. 5A), and we confirmed all copies had 0 support (Fig. S16). As sequencing coverage is much higher in the retained compartment than in the eliminated compartment, with a mean >100 in all four species (Table 1), we had ample opportunity to detect PDE. Our results thus show none of these copies are cleaved during PDE.

As previously shown, some specific substitutions are found at elimination junctions, where cleavage is induced during PDE (Fig. 3B). To explore this, we mapped the single substitutions observed in all the one-substitution copies in the retained compartments, and compared them with those observed at junctions (Fig. 5C). Across all four species, all three possible substitutions are observed at almost all of the seven conserved positions. In rare cases, the few tolerated substitutions at junction SFEs we identified are also observed. For instance, the ‘C>T’ substitution at position 1 is observed a total of 8 times across the four species, and the ‘A>G’ substitution at position 6 a total of 3 times (Fig. 5C). This suggests these substitutions can variably maintain, or lead to inactivation, of PDE.

We also tallied all perfect occurrences of the two motifs (i.e., those with no substitutions in the conserved positions) but allowing for inner sequence sizes ranging 54-74bp. We found many occurrences in the retained compartment across the four species (Fig. 5D), all of which were outside of the conserved 63-65bp found at junctions, with one exception in *M.spiculigera*: this is the same SFE copy missing the terminal G/C nucleotide mentioned above. In some cases, the distances were as close to 63-65bp as 62 and 66 bp (Fig. 5D). Here also, none of these occurrences had any breakpoint support (Fig. S16).

These results strongly suggest that most substitutions in the motifs, and slightest changes to the inter-motif distance, are sufficient to inactivate the *Mesorhabditis* SFE.

#### The consensus SFE is more abundant in genomes than expected at random

Finally, we tested whether observing this many copies of the consensus SFE in *Mesorhabditis* genomes is unexpected. For this, we computed the individual frequency of all possible 8 bp sequences (also called 8-mers) in each of our four genomes. We grouped together 8-mers with different nucleotides at the second position, as this position is degenerate in the consensus SFE (Fig. 3A). We then computed the probability of observing, at any given position in a genome, one of these 8-mers and its reverse complement. Mathematically, this probability does not depend on the distance between the two 8-mers (see Methods).

We found that the pair of 8-mers corresponding precisely to the consensus SFE was strongly enriched, compared to the random expectation, specifically at the distances of 63-65 bp across all four species (Fig. 6A). Only a few other 8-mer pairs had this profile, and none of these were shared across all four species (Fig. S17 and Methods). We performed the same experiment for copies of the consensus SFE with exactly one substitution in either of the two motifs (and not copies with zero substitutions, as above) and found that they are not enriched at the 63-65 bp distance in any of the four species (Fig. 6B).

**Fig. 6:**
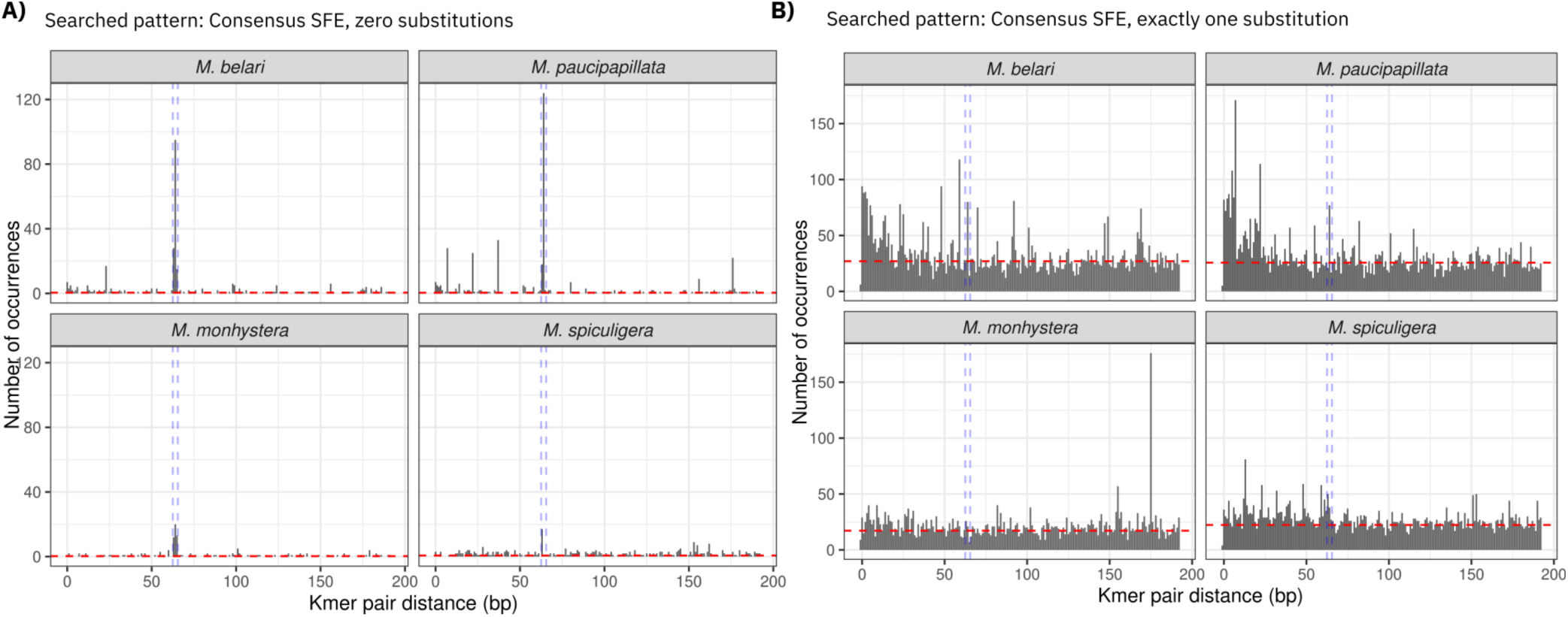
The consensus SFE is found more frequently than expected at random, specifically in the eliminated compartment. **A.** Perfect occurrences of the consensus SFE were searched in the genomes of the four *Mesorhabditis* species. The number of observed occurrences (y-axis) for each inter-motif distance between 0 and 200 bp (x-axis) is shown with black bars. The expected count is shown as a horizontal dotted red line, computed from the genome-wide observed frequency of the consensus SFE’s 8 bp motif, ‘C.TTAATG’ (see Methods). The conserved 63-65 bp distance is delimited by vertical blue dotted lines. A strong peak above the expectation is consistently observed for all four species. **B.** The same analysis was performed as in panel **A**, except that all copies of the consensus SFE with exactly one substitution in either motif, at one of the 7 conserved positions, were searched for in genomes. Here, the 63-65 bp distance is not enriched above the expected background (red dotted line) in any of the four species.

Our results thus suggest that a process has duplicated the consensus SFE specifically in the eliminated compartment, and/or that such copies, whenever they arise, are under purifying selection to be maintained, while mutated copies of the SFE have not been duplicated or are not under purifying selection to be maintained.

## Discussion

### SFE origin and evolution

We identified a remarkable consensus sequence for elimination (SFE) that specifies PDE breakpoint sites in *Mesorhabditis* species. The *Mesorhabditis* SFE consists of two highly-constrained 8 bp motifs separated by variable nucleotides, but at a highly-constrained (63-65 bp) distance. The same SFE was found within the four species of *Mesorhabditis* studied here, consistent with a single evolutionary origin for this motif. The *Mesorhabditis* SFE is thus likely at least as old as the common ancestor of the species studied here, which is estimated at ∼80Mya (Fig. 1B). The *Mesorhabditis* SFE motif is strongly constrained across the four species: just a few single-nucleotide variants are found at elimination junctions, most of which are found in all four species (Fig. 3B). The *Mesorhabditis* SFE also displays species-specific peculiarities, with species-specific differences in the recognised motifs (Fig. 2B), tolerated motif variants (Fig. S18), and inter-motif distances (Fig. 2C).

These results suggest the molecular machinery responsible for SFE recognition also has a single evolutionary origin in *Mesorhabditis* and that it possesses a small, shared degree of structural tolerance for SFE recognition in all four species. In addition, this protein, or complex of proteins, would have co-diverged with the SFE at different points in the *Mesorhabditis* phylogeny.

At the level of the Rhabditina, in which three distinct clades perform somatic PDE - one including *Oscheius* and *Auanema*, one including the basal *Caenorhabditis* and one including *Mesorhabditis* - the observed SFEs are completely distinct in sequence and structure. In *Oscheius tipulae* and *Auanema rhodense*, it consists of a 29 bp sequence cleaved at its middle (29,31), whereas in *Caenorhabditis*, ∼15-24 bp motifs are positioned away from the breakpoint site (15). None of the conserved nucleotides in these motifs share sequence with the 8 bp motif found in *Mesorhabditis*. This is compatible with two evolutionary scenarios: either PDE was present in the common ancestor of all three clades, was lost many times and the SFE turned over in these three clades; or PDE itself was gained and lost several times independently. Interestingly, we note that in the ciliates *Tetrahymena* and *Euplotes*, motifs have also been found at sites of chromosome breakage followed by telomere addition, with sequences that are entirely different from each other and from nematode SFEs (17,43,44), suggesting an additional level of convergent evolution.

### SFE constraints

In addition to the low levels of natural diversity found at junction SFEs, we found that CRISPR-based introduction of small substitutions, insertions and deletions at endogenous SFEs inactivated them. The consensus SFE is thus necessary for PDE in *Mesorhabditis*. In *Oscheius tipulae*, where a different SFE is found, CRISPR-based knock-outs and knock-ins showed that the *O. tipulae* SFE is both necessary and sufficient to trigger PDE (29,33). In ciliates, the SFE identified in *Tetrahymena thermophila* (called chromosome breakage sequence in that study) was also shown to be necessary and sufficient to trigger PDE, with neo-telomere addition (44).

Our genomic data suggest the *Mesorhabditis* SFE is also sufficient for inducing cleavage during PDE. We found that many, if not all, perfect copies of the consensus SFE in the eliminated compartment are cleaved (Fig. S12), and these copies are found in many different eliminated regions (Fig. 5B and Methods). Conversely, in the retained compartments, all consensus SFE occurrences had substitutions in the conserved motif positions (Fig. 5C), or inter-motif distances outside the conserved 63-65 bp, including as close as 62 and 66 bp (Fig. 5D). We found no evidence of cleavage at these occurrences in our read data, and they are also found throughout the retained genome (Fig. S19). Our data thus suggest that wherever the consensus SFE is found perfectly, it induces cleavage during PDE, and whenever it is not, it does not, regardless of the genomic location. However, only experimental knock-ins of the *Mesorhabditis* SFE can truly demonstrate this, which has remained unsuccessful in our hands so far.

### Breakpoint geometry

We found that the breaks produced at junction SFEs occur at a conserved distance of ∼35 bp from each motif. Because the SFE is composed of two identical motifs on two different strands, this conserved distance may be due to two identical proteins recognising the same motif that could induce breaks at the same relative distance (Fig. 4C). This hypothesis is additionally supported by the same variants being tolerated independently in the two motifs at junctions (Fig. 3B). Because the two 8 bp motifs are largely reverse-complementary on each strand, it may also be that a single complex recognises hairpin structures, such as a DNA cruciform, formed following de-annealing of the DNA duplex (e.g. during replication). Regardless, our bioinformatic analyses suggested a model where a ∼5 bp, 3’ overhang intermediate occurs after DNA breakage and prior to break healing by neo-telomere addition (Fig. 4C). We validated this hypothesis *in vivo*, using ligation-mediated PCR (LMPCR). In other nematodes, the breakpoint geometry of PDE DSBs has not been resolved: END-SEQ data (45) in *O. tipulae* and in the parasitic nematode *Ascaris* suggest DSBs produce a 3’ overhang, but of unknown size due to extensive 5’-3’ resection (29,46). Whether resection of the DSB also occurs in *Mesorhabditis* remains to be tested.

In the ciliate *Paramecium tetraurelia*, LMPCR revealed that DSBs at internal eliminated sequences (IES) have 4 bp, 5’ overhangs (42). This geometry was known to be produced during *piggyBac* transposon mobilisation, which was an important clue in identifying *PiggyMac*, the domesticated transposase responsible for IES excision in *P. tetraurelia* (47). To our knowledge, there is no known nuclease that leaves a precise 5 bp 3’ overhang, precluding prior speculation on the nature of the *Mesorhabditis* PDE nuclease.

### SFEs and the elimination process

We found that both ends of DSBs at junctions are healed by neo-telomere addition. Telomere addition is thus not sufficient to specify which fragment to maintain or to eliminate during PDE. Nematode chromosomes are holocentric, so that centromeres and kinetochores are assembled all along chromosomes during mitosis and meiosis (48,49). However, we previously found using cytology that the eliminated fragments stay near the metaphase plate during the mitotic division of elimination, and that they likely do not assemble functional kinetochores (30). The absence of kinetochores on eliminated fragments during PDE was also observed in *Ascaris* (13,50).

One possible explanation of this phenomenon is if the eliminated fragments are too small to permit proper kinetochore assembly. We have found tentative evidence of this in *Mesorhabditis* (Fig. 5B). In this scenario, the presence of so many breakpoint sites via SFEs in the eliminated compartment, which are rather homogeneously distributed (Fig. 5B), would mechanistically guarantee the elimination of the resulting small fragments. It may also be that centromeres are absent from eliminated fragments already prior to the mitotic division of elimination. In *C. elegans*, about 100 centromeres are formed per chromosome during mitosis, and they are not entirely homogeneously distributed along chromosomes (48). We do not yet know if this is also the case in *Mesorhabditis*.

Alternatively, the presence of cleaved SFEs in the eliminated compartment could ensure that if and when a junction SFE is inactivated by spontaneous mutations, downstream SFE copies act as the new junctions, perhaps as a fail-safe mechanism. We have found evidence of this one of our CRISPR mutant lines, produced in *M. belari*. We note that these mutant lines, which have one less PDE breakpoint compared to wild-type animals, showed no detectable phenotypes. For instance, in some mutants, 72 kb of extra DNA are maintained in somatic cells; we found 13 predicted genes in this region, most of which have no RNA-Seq expression in populations (data not shown). This is consistent with our previous findings of the eliminated compartment in *Mesorhabditis* bearing few genes, many of which are pseudogenes or poorly-conserved across species (30). We therefore hypothesise that the retention of this 72 kb region had no impact on the fitness of the mutants.

In *Oscheius*, *Auanema, Caenorhabditis*, the eliminated compartment is also enriched for motifs closely resembling, or identical to, the junction SFEs, compared to the retained compartment (15,29,31). In *O. tipulae*, these SFEs in the eliminated genome were also shown to be cleaved (29), and in ascaridids, despite no motifs being associated with cleavage sites, additional PDE cleavage sites were also found in the eliminated compartment (46). This property may thus be generally important in nematodes. Testing whether it provides a selective advantage will require future population genetic data, to characterise the evolutionary constraints acting on SFEs.

### SFE duplications

Overall, we find many more copies of the consensus SFE in genomes than expected at random (Fig. 6A), and the consensus SFE was the only motif with this property in all four *Mesorhabditis* genomes. What could have mediated these patterns?

One hypothesis is that consensus SFE copies, whenever they arise, are under purifying selection to be maintained through having a functional and evolutionarily constrained role during PDE. Whether this is the case, both for junctions and for the SFE copies in the eliminated compartment that induce further cleavage during PDE, can be tested in the future using population genetic data.

A related hypothesis is that the source of SFE overrepresentation in genomes is an active process of duplication. One well-known source of sequence duplication is the activity of transposable elements (TEs). As a preliminary line of evidence, we found a good correlation between the number of copies of cleaved SFEs in *Mesorhabditis* genomes and the number of TE copies in the eliminated compartments (r=0.76), while the correlation was much weaker with the number of TE copies in the retained compartment (r=0.28) (Fig. S20). However, in both cases the coefficients did not significantly deviate from 0 by correlation tests (p=0.24 and p=0.72 respectively); more than four genomes would likely be needed to discover significant associations.

In addition, we note that the structure of the *Mesorhabditis* SFE closely resembles that of miniature inverted transposable elements (MITEs), small DNA transposons that possess small terminal inverted repeats (reverse-complementary) at their extremities and are non-autonomous, i.e. do not encode their own transposase (51). The *Mesorhabditis* SFE indeed possesses two 8 bp inverted repeats and most likely does not encode any protein (any nucleotide can occur in the short 63-65 bp inter-motif sequences; Fig. S6), and we found no RNA-Seq evidence overlapping SFEs (data not shown). Thus, the SFE itself may be, or be a remnant of, a non-autonomous DNA transposon. We note that the mobilisation of the *Mesorhabditis* SFE as a MITE and its cleavage during PDE are two conceptually distinct processes, as the first involves inducing DNA breaks at the extremities of the SFE and the second in its middle.

Formally testing a link between the evolutionary history of TEs and that of SFEs can also be tested in the future using population genetic data.

## Materials and Methods

### Nematode culture and sequencing

For this study, we cultured *Mesorhabditis belari* strains JU2817 and JU3154, *Mesorhabditis paucipapillata* strain JU3003, *Mesorhabditis monhystera* strain JU2855 and *Mesorhabditis spiculigera* strain AF72. All strains were grown at 20°C on agar plates containing Nematode Growth Media and seeded with *E. coli* OP50, following the established procedure for *C. elegans* (52).

To produce staged cultures, we used axenisation. After collecting worms in 6 ml of M9 in a 15 ml Falcon tube, 1 ml of 1M NaOH plus 3 ml of 2.6% bleach are added. Only embryos resist the treatment due to their protective eggshells. The tube is regularly shaked until only few carcasses are left visible, and three rounds of centrifugation for 1 min at 800g, removal of the supernatant, and washing in 12 ml of M9 are performed The resulting embryo pellet can be laid on plates without *E. coli* OP50 to hatch and will arrest in larval stage L1. Synchronised cultures can then be started by washing the larvae from the plates in M9 and moving them to plates with *E. coli* OP50.

For DNA sequencing of *M. belari* JU2817, *M. monhystera* JU2855 and *M. spiculigera* AF72, we used the same data as in our previous work (35) and refer the reader there for methods.

For DNA sequencing of *M. belari* JU3154, we used the same approach as for *M. monhystera* JU2855. 200 μl of nematode pellets were snap fro-zen in liquid nitrogen and thawed at 37 °C three times for breakage of the cuticle. These were vortexed in 600 μl of Cell Lysis Solution (Qiagen ref. 158906) and 6 μl of proteinase K (17 mg/ml; Sigma-Aldrich) and then incubated for 3 h at 65 °C with gentle shak-ing. After addition of 40 μl of RNAse A (5 mg/ml; Roche), samples were incubated 1 h at 37 °C, then 5 min on ice with 200 μl of Protein Precipitation Solution (Qiagen ref. 158910). After 10 min centrifugation at 13,000 rpm, 4 °C, the supernatant was precipitated with 600 μl of isopropanol, incubated 10 min at room temperature, and centrifuged for 30 min at 13,000 rpm, 4 °C. The pellet was washed twice with 70% ethanol, centrifuged, dried for 1 h under a hood, and then dissolved in 30 μl of water. The sample was processed by BGI (China) for high-fidelity (HiFi) library preparation and sequencing on a PacBio Revio machine. In addition, a 70 mg pellet of adult-enriched nematodes, without DNA extraction, was processed by the MGX platform (Montpellier, France) for Hi-C library preparation (Arima-HiC kit) and paired-end sequencing (2× 150 bp) on an Illumina NovaSeq 6000 machine.

For *M. paucipapillata* JU3003, we performed high molecular weight DNA extraction of a frozen pellet using the Monarch® HMW DNA Extraction Kit for Tissue (NEB) with the following modifications. We initially added 50 µl of the lysis buffer mix and used a pestle to grind to the frozen pellet. We added the rest of the lysis buffer and transferred the mix in a 2 ml DNA LoBind^Ⓡ^ Tube (Eppendorf). The mix was digested at 56℃ in a Thermomix C (Eppendorf) at 750 rpm for 2 hrs. After RNA digestion, we centrifuged the sample for 5 min at 2500 rcf and transferred the supernatant to a new 1.5 ml DNA LoBind^Ⓡ^ Tube (Eppendorf). We added 30 µl of lysis buffer to the supernatant and placed the sample on ice for 5 min. We added 300 µl cold Protein Separation solution and inverted the sample by hand for 1 to 2 min. We placed the tube on ice for 10 mins, before centrifuging at 16,000 rcf for 25 min at room temperature. We then transferred the supernatant to a new 2 ml DNA LoBind^Ⓡ^ Tube (Eppendorf) and added two glass beads. We added 550 µl Isopropanol and inverted the sample several times by hand before we placed it in a rotating mixer for 5 min at 7 rpm. From here we followed the recommended protocol steps. The extracted DNA was sheared twice using Megaruptor 3 (Diagenode). The sheared DNA was SPRI cleaned with 0.81x of ProNex beads (Promega). The PacBio libraries were prepared by the Sequencing Operations core at the Wellcome Sanger Institute. Hi-C library preparation and sequencing were performed by the Scientific Operations: Sequencing Operations core at the Wellcome Sanger Institute. A 25 mg pellet of adult-enriched nematodes was processed using the Arima Hi-C version 2 kit following the manufacturer’s in-structions. An Illumina library was prepared using the NEBNextUltra II DNA Library Prep Kit and sequenced on one-eighth of a NovaSeq S4 lane using paired-end 150 bp sequencing.

### Genome assembly

For all five strains, we generated PacBio HiFi and Hi-C data for genome assembly. For three of these (*M. belari* strain JU2817, *M. monhystera* strain JU2855 and *M. spiculigera* AF72), we re-used the genome assemblies produced in (35). For *M. belari* JU3154 we used the same methods as in (35), with alterations to deal with PDE.

We first assembled the HiFi reads into contigs representing a single, unphased haplotype with hifiasm v0.19.5 (53) (-s 0.55 --primary). Reads were mapped to the assembly using minimap2 v2.29 (54), and haplotypic duplications (heterozygous regions collapsed into a single contig) were removed from the primary assembly with purge_dups v1.2.6 (https://github.com/dfguan/purge_dups). Here, only contig extremities labelled as ‘HAPLOTIG’ or ‘OVLP’ were removed (get_seqs -e <(grep -E “HAPLOTIG|OVLP” dups.bed) assembly.fa) not those labelled ‘JUNK’, corresponding to low-coverage extremities, as these can correspond to eliminated sequences, which are sequenced at much lower coverage than the retained sequences. For each assembly, the coverage cutoffs used to delineate haploid from diploid coverage contigs were provided manually, after visual inspection of read coverage plots produced using GenomeScope v2.0 (55) and purge_dups. The cutoff files are provided with this paper, see data availability section. After purging, we used the Hi-C reads for scaffolding. Due to excess sequencing coverage, we first randomly subsampled the reads to an expected depth per position of ∼80X, using seqtk (https://github.com/lh3/seqtk). We used 10% of all read pairs for *M. belari* JU2817, *M. paucipapillata* JU3003 and *M. spiculigera* AF72 and 20% of all read pairs for *M. belari* JU3154 and *M. monhystera* JU2855. The Hi-C reads were mapped to the purged assemblies with bwa v0.7.17 (56) (bwa mem -SP5M) and scaffolded the contigs with YaHS v1.2a.2 (57). Here, the --no-contigs-ec option was used to prevent removal of scaffold extremities with low Hi-C contact support, as these can correspond to eliminated sequences - again, sequenced at low coverage. We then removed any contaminant scaffolds (e.g. bacterial food) with BlobToolKit v4.3.9 (58), based on abnormal coverage of the HiFi data or GC content and aberrant sequence similarity to non-nematode clades.

After initially running hifiasm in the workflow above, we also implemented a step to specifically assemble past somatic telomeres. As reads from somatic cells contain telomere arrays at elimination breakpoints, they can halt the assembly process, leading to somatic, not germline chromosomes (Fig. 2A). To avoid this and assemble germline chromosomes instead, we aligned our sequencing reads to the initial assembly using minimap2 v2.29 and provided the aligned reads and the assembly to delfies v.0.11.0 (36), a tool we developed to detect putative sites of PDE through detection of neo-telomere addition. delfies can detect two types of PDE breakpoints: breakpoints where reads from somatic cells are aligned onto a germline genome region, called ‘S2G’ breakpoints, and breakpoints where reads from germline cells are aligned to a somatic genome region, called ‘G2S’ breakpoints. Using samtools v1.21 (59), we extracted all the reads overlapping ‘G2S’ breakpoints detected by delfies, and using seqkit v2.4.0 (60), we flagged all reads at these locations containing a minimum of 10 repetitions of the nematode telomeric repeat unit ‘TTAGGC’, with up to one mismatch (seqkit locate -m 1 -p ‘TTAGGC_10_’). These reads were removed from the initial sequencing data files using samtools, and a new assembly was performed with hifiasm, followed by the workflow described above. This strategy was used for the JU2817 and AF72 assemblies, not for the JU2855 and JU3154 assemblies, as it led to lower assembly quality scores (see below). For the remaining strain, *M. paucipapillata* strain JU3003, we used the assembly produced by Tree Of Life at the Wellcome Sanger Institute (61).

For *M. paucipapillata* JU3003, the assembly process largely followed the Tree of Life genome assembly pipeline (62). In brief, PacBio HiFi reads were assembled using hifiasm v0.25 (53), with Hi-C data used for haplotype phasing. Haplotypic duplication was removed using purge_dups v1.2.6 (https://github.com/dfguan/purge_dups). Hi-C reads were aligned to the purged assembly using bwa-mem2 v2.2.1 (63), and the resulting alignments were processed and duplicate reads marked using samtools v1.15.1 (59). Contigs were scaffolded using the Hi-C alignments with YaHS v1.2.2 (57).

For all input sequencing reads, initial checks for sufficient coverage and heterozygosity levels were performed using GenomeScope v2.0. For all assemblies, quality control was performed at each step of the assembly workflow using BUSCO v5.8.0 (64) (with the genes in the ‘nematoda_odb10’ lineage), and once at the end of the assembly workflow using Merqury v1.3 (65). For visual inspection of the scaffolding results, Hi-C contact maps were produced and visualised using Juicer (66). For metrics on the finished assemblies, see Table 1.

### Mesorhabditis phylogeny

We used the *Mesorhabditis* phylogeny we built in our previous work (35) from 422 genes present in single-copy across all assemblies (out of 3131 BUSCO searched genes). For details on the methods, we refer the reader to that paper. We dated the phylogeny using a recently-published chronogram of 23 species from the sub-order Rhabditina, to which *Mesorhabditis* belongs (32): Fig. S3 from that paper dates the last common ancestor of *M. belari* and *M. spiculigera* to ∼80 Million years ago.

### Breakpoint detection

To detect breakpoints, we aligned the PacBio HiFi reads to the assembled genome using minimap2 v2.29, flagged duplicates with GATK’s Picard v4.3.0 (67), and passed the alignments and the reference genome files to delfies v.0.11.0 (delfies --telo_forward_seq ‘TTAGGC’ --breakpoint_type all --min_mapq 20 --min_supporting_reads 6), our tool for PDE breakpoint detection.

We manually validated all PDE breakpoints using the Integrative Genomics Viewer (IGV) v2.19.3 (68). We checked that at least 10 well-mapped reads contained telomeric repeat softclips, that these made up a majority of the read coverage (as mostly somatic cells are sequenced), and that at least 3 well-mapped reads extended into the eliminated side of the junction. We define a well-mapped read as a read with MAPQ>=20, corresponding to a probability of the alignment coming from another location in the genome <=1%, and not marked as ‘DUP’ (duplicate), ‘SECONDARY’ (alternative mapping locations for a read) or ‘SUPPLEMENTARY’ (chimeric, or split, mapping locations for a read). All breakpoints are provided with this paper, see data availability section.

### Classifying genomes into retained and eliminated compartments

To perform genome classification, we implemented a two-step procedure based on the breakpoints identified using delfies, plus coverage of aligned sequencing data. For each assembly, we mapped sequencing reads to the assembly with minimap2 v2.29 and computed the mean coverage of well-mapped reads in 1 kb consecutive, non-overlapping windows along the entire genome using BEDtools v2.31.1 (69) (bedtools makewindows followed by bedtools coverage).

We then implemented classification using a custom Python script. In the first step, we performed an initial genome classification using only all of our manually-curated delfies breakpoints (available with this paper, see data availability). Each breakpoint has a ‘polarity’, in that the telomeric softclips from somatic chromosomes occur at (or ‘point’ towards)either the 3’ or the 5’ extremity of an assembled scaffold. We classified the extremity pointed to by the softclips as eliminated, and the other extremity as retained, and enforced that when multiple breakpoints occurred on a scaffold, the classifications induced by each breakpoint were consistent across breakpoints.

From this initial classification, we collected all the coverages occurring in eliminated and retained regions and fitted a normal distribution to the entire compartment, using SciPy v1.16 (scipy.stats.norm.fit). Visual inspection of the coverage distributions indicated the data did not truly fit normal distributions, confirmed by failure to pass normality tests (scipy.stats.normaltest, p-values <0.00001) in all cases. The fit was especially poor for the eliminated compartment, which displayed a long tail of high-coverage values, likely due to its high repeat content (30). However, in all cases, the mean of the two distributions differed markedly: for example, in JU2817 the mean coverage in the retained compartment is 109, compared to 9 in the eliminated compartment (Table 1). We thus used these fitted distributions for reclassification.

In the second step, we reclassified individual regions initially classified as eliminated or retained. For each region, we performed a one-sample Kolmogorov-Smirnov test (scipy.stats.ks_1samp) test against the null hypothesis that the set of coverage values in a given classified region fits the global normal eliminated, or retained, distributions. We then assigned each region to the classification of the distribution with the lowest test statistic. To account for regions with extreme values of coverages, we set a region’s classification to ‘Unclear’ if the median value of all its 1 kb coverage values was outside 1.5 times the standard deviation of its assigned classification’s globally-fitted normal distribution.

Finally, we visually inspected all classified scaffolds of size >1 Mb in IGV, and set to ‘Unclear’ any remaining regions where, based on coverage patterns and the locations of the closest elimination junctions, we were not clearly convinced a region was truly eliminated or retained. The final classifications are available with this paper, see data availability section.

### Estimating the number of somatic chromosomes

To estimate the haploid number *n_s_* of somatic chromosomes after PDE, we used the number *n*_j_ of elimination junctions. First, we note that given all germline telomeres are eliminated during PDE, there are at least two expected elimination junctions per germline chromosome. In addition, each internal block of eliminated sequence on a germline chromosome is bounded by two elimination junctions and increases *n_s_* by 1, compared to the haploid number of germline chromosomes *n*_g_ (classically called simply n). Thus the formula relating *n*_j_, *n_s_* and *n*_g_ is:

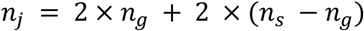

where the first term corresponds to germline telomeres, and the second to internal blocks. The germline terms cancel out, giving:

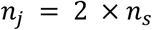

Thus *n_s_* can simply be estimated as 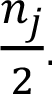. Some junctions are located inside eliminated regions, not at the transition of retained and eliminated regions, likely due to assembly artifacts (Fig. S19). Keeping only junctions identified as likely true somatic extremities, we measured *n*_j_ = 44 for *M. belari*, 27 for *M. paucipapillata*, 28 for *M. monhystera* and 21 for *M. spiculigera*. Rounding down to the lowest integer, we thus get minimal *n_s_* estimates of 22 for *M. belari*, 13 for *M. paucipapillata*, 14 for *M. monhystera* and 10 for *M. spicugliera*. In all species, *n_s_* > *n*_g_, indicating the presence of internal eliminated blocks of DNA. These numbers are in agreement with cytological observations (30).

### Motif elicitation

From the sequences in and around validated breakpoints, we looked for motifs using MEME v5.5.7 (70), looking for any number of repetitions of up to three different motifs of between 4 bases and 10 bases, each occurring on one or both DNA strands (-dna -nmotifs 3 -minsites 15 -mod anr -minw 4 -revcomp -maxw 10). We tailored this command after visually observing that, even on the unaligned breakpoint sequences, two conserved ∼8 base motifs occurred either side of each breakpoint. The MEME outputs, allowing visualising the identified motifs and their occurrences in breakpoint sequences, are provided with this paper, see data availability section.

We then systematically looked for the *Mesorhabditis* consensus SFE (Fig. 3A), or small variations thereof (Fig. S18) using custom Python scripts. Across our four analysed genomes, we found a total of 2838 occurrences. We checked that all our manually-validated elimination junctions matched one of these SFE patterns. This was the case in JU2817, JU3003 and AF72. In JU2855, four elimination junctions were not covered by SFE patterns: ‘scaffold_4:12533840-12533841’, ‘scaffold_10:9870572-9870573’, ‘scaffold_10:121392-121393’, ‘scaffold_11:55736-55737’. In all four cases, small ∼1 kb arrays of somatic telomeric repeats were erroneously assembled in the germline genome, interrupting the *Mesorhabditis* consensus SFE which we could clearly identify in IGV. These four junctions were discarded from analyses.

### Head-body PCRs to validate elimination junctions

To confirm the elimination of specific sequences in the soma, we separated the head (soma only) from the body (soma and germline) of each tested individual and performed PCR on both tissues in parallel (Fig. S2). For each tissue, we tested two primer pairs. One amplifies a retained region, called ‘R1-R2’, and is thus expected to be positive in both head and body, while the second amplifies a region that is partly eliminated, called ‘R1-E1’ and is thus expected to be positive in the body only (Fig. S2). In parallel, for all elimination junctions tested in *M. belari*, for each tested worm we performed two controls. As a first control, to test for the presence of *M. belari* DNA in each sample, we amplified the ribosomal RNA large ribosomal subunit (LSU, 28S) with primers 5’-ACAAGTACCGTGAGGGAAAGTTG (forward) and 5’-TCGGAAGGAACCAGCTACTA (reverse). As a second control, to test for correct tissue dissection, we amplified a region we knew to be eliminated from previous work (30) that we call ‘1060’ with primers 5’-ACCTGTACACCATTGAGACTGA (forward) and 5’-ACTGCGTTCGCCGTACAA (reverse). As it is eliminated, ‘1060’ should be amplified in the body but not in the head.

Adult nematodes were dissected with a razor blade in a watch glass containing M9 and both parts were pipetted separately and lysed in 10 µl of Worm Lysis Buffer (1X DreamTaq buffer, 1 mM MgCl2, 0.45% Tween20 and 0.17 mg/µl of Proteinase K). The mix was then incubated for 1 h at 65°C and 10 min at 95°C. PCRs were performed with DreamTaq Polymerase, specific primers and 2 µl of the lysed DNA mix. Cycling conditions: 5 min at 95°C, 35 cycles of 30 s at 95°C, 30 s at 58 to 62°C and 1 to 4 min 30 s at 72°C, and ending with 5 min at 72°C, with annealing temperatures and extension times adapted to primer sequences.

An example PCR gel for one of the tested elimination junctions in *M. belari* JU2817 is shown in Fig. S2, together with the LSU and ‘1060’ controls. The sequences of all PCR primers, and the number of biological replicates for each elimination junctions we tested, are provided in Table S1. In total, we tested 7 elimination junctions in *M. belari* (JU2817) and 3 elimination junctions in *M. spiculigera* (strain AF72). All biological replicates were concordant and positive for PDE (Table S1).

### SFE mutants by CRISPR

Two elimination junctions in *M. belari* strain JU2817, located at ‘scaffold_9:366150-366230’ and ‘scaffold_1:261717 -261797’ were targeted for CRISPR mutagenesis. Mutants were generated either by CRISPR-Cas9 or by CRISPR-Cas12 depending on the targeted junction. For each targeted junction, we also simultaneously targeted the conserved gene *unc-22* in a co-CRISPR. *unc-22* gives rise to the ‘twitcher’ phenotype when mutated (71) and was used as a phenotypic reporter of successful injection. For injection, young *M. belari* JU2817 female adults were isolated, the gonad injected using a microinjector (Eppendorf Femtojet 4i), and females placed on individual plates. Individual gravid females picked from plates containing twitcher worms were re-isolated on plates, left to lay eggs and the mother was screened by PCR and Sanger sequencing to check for mutations at the junction.

For each targeted junction, two mixes were prepared. In the first, 5 µg of Cas9 (Merck) or Cas12 enzyme (Integrated DNA Technologies) is mixed with 1.5 µL of two sgRNAs targeting a given elimination junction (45 µmol/l) at 37°C for 10 min. In the second mix, the same amount of Cas enzyme and sgRNAs are mixed, also at 37°C for 10 min, but using sgRNAs targeting the gene *unc-22*. After 20 min on ice, the two mixes are pooled, 1 µL Hepes (225 mM) is added, and the final mix is centrifuged at 8000 rpm for 10 min at 4°C.

We obtained a total of 5 mutant lines across the two targeted junctions. For each line, we tested if the junction was cleaved during PDE by head-body PCR, performing between 6 and 25 biological replicates. An example result of head-body PCR in the mutant line ‘5scaf-21’ is shown in Fig. S8. The sequences of the single guide RNAs (sgRNAs), the Cas proteins and a description of the mutations we obtained are provided in Table S2.

#### Head-body PCRs on mutant worms

To test whether perfect copies of the consensus SFE present in the eliminated compartment were cleaved, we performed head-body PCRs, as described above, on the closest SFEs to the two junctions we mutated by CRISPR, in specific mutant lines where the elimination junction was no longer cleaved during PDE (Table S2). The primers for these head-body PCRs are provided in Table S1.

For the junction at ‘scaffold_9:366150-366230’ in the *M. belari* JU2817 genome, the closest SFE is located ∼19 kb upstream in the eliminated compartment, at ‘scaffold_9:345897-346977’. This SFE has a ‘T>G’ substitution at position 4 of the consensus motif (i.e., compared to ‘C.TTAATG’), a variant that was never observed at elimination junctions across any of our four *Mesorhabditis* species (Fig. 3B). We thus expected it would not be cleaved during PDE. We found that this SFE was indeed not cleaved during PDE in 3/3 worms in mutant line ‘5scaf9-21’ (mutant 1 in Fig. 3D) and 3/3 worms in mutant line ‘5scaf9-3’ (mutant 2 in Fig. 3D).

For the junction at ‘scaffold_1:261253-262254’, the closest SFE is located ∼72 kb upstream in the eliminated compartment, at ‘scaffold_1:189537-189617’. This SFE is a perfect copy of the consensus SFE, so that we expected it would be cleaved during PDE. We found this SFE was cleaved during PDE in 8/8 worms from the mutant line ‘5scaf1-108’ (mutant 5 in Fig. 3D).

### Ligation-mediated PCR (LMPCR)

#### Protocol

For LMPCR, we used protocols adapted from (41,42). To avoid introducing exogenous DNA breaks, no vortexing was performed from DNA extraction up to and including ligation. Synchronised cultures were produced by bleaching, as described above. From synchronised cultures, once young embryos (2 to 5-cell stages) were visible on plates, worms were harvested in M9 and bleached to obtain embryo pellets.

From 100-200 μl of embryo pellets (either fresh or stored at -20°C), we extracted genomic DNA using a protocol adapted for high molecular weight DNA extraction from nematodes. In a 1.5 ml Eppendorf tube, 600 μl of Cell Lysis Solution (Qiagen ref. 158906) and 6 μl of proteinase K (17 mg/ml; Sigma-Aldrich) were added to the pellet and the tube was incubated overnight at 65°C with gentle shaking (250 rpm). The following day, 10 μl of RNAse A (20mg/ml; Roche) was added followed by incubation for 1 hr at 37°C, 200 μl of Protein Precipitation Solution (Qiagen ref. 158910), then 5 min on ice. The tube was centrifuged 10 min at 13000 rpm, 4°C, and the supernatant was collected in a new tube and precipitated with 600 μl of Isopropanol. After 30 minutes incubation on ice the nucleic acids were pelleted by centrifugation 30 min at 13000 rpm, 4°C. The supernatant was carefully removed, 600 μl of 70% fresh ethanol was added to the pellet, followed by centrifugation for 10 minutes at 13,000 rpm, 4°C. The supernatant was removed and the tube was dried (cap open covered in Saran wrap), in a dry bath for 15 minutes at 37°C. The pellet was dissolved in 40 μl of H_2_O (Millipore) and resuspended for 30 minutes at 37°C in a dry bath. DNA extracts were stored at 4°C. DNA concentrations were estimated by optical density by NanoDrop (Thermo Scientific) and QuBit (Invitrogen), taking the QuBit estimates for subsequent ligation experiments.

Double-stranded linkers were prepared by mixing 4 µl of each oligo at 100 pmol/µl, 10 µl Tris 1M pH 7.4 and 22 µl H_2_O in a 1.5 ml Eppendorf tube, incubating in a dry bath at 95°C for 5 min and cooling at room temperature for 1 hour. Linkers were then frozen at -20°C. Ligations were performed by mixing, in a final volume of 20 µl, 300 ng of early embryo genomic DNA, 2 µl of 10X Taq DNA ligase buffer (NEB M0208), 2 µl of Taq DNA ligase (80U/µl NEB M0208), 1 µl of linker from above (20 pmol/µl), and H_2_O, in a 1.5 ml Eppendorf tube, and incubating at 45°C for 15 min in a dry bath. Unligated linker was then removed by magnetic bead-based nucleic acid purification. 36µl of JetSeq Clean (BioLine) was added (1.8 times the volume of ligated DNA), incubated 8 min at room temperature, followed by 2 min in a magnetic rack to separate the paramagnetic beads. The supernatant was removed and the beads washed with 400 µl 70% fresh ethanol twice, separating the beads in the magnetic rack for 30 seconds each time. The supernatant was removed and the beads dried in the eppendorf, cap open, at room temperature for 5 min. DNA was eluted by taking the tubes with beads off the magnetic rack, adding 20 µl H_2_O (Millipore), and pipetting slowly to mix. The eluted DNA was collected by returning the tube to the rack and removing the supernatant after 30 s.

PCRs were performed with Phusion high-fidelity polymerase (NEB M0530) using 13 µl of the purified DNA for the ligation PCRs (called ‘Li’) or 6 µl of the purified DNA for the PCRs to validate the presence of embryos undergoing PDE (called ‘Em’). For the first PCR, 35 cycles at a Tm of 61°C with 30 s denaturation at 95°C and 30 s extension at 72°C. For the second, nested PCR, 2 µl of a 1:100 dilution of the first PCR product was used, with 15 or 17 cycles at a Tm of 63°C with the same cycling times as above. For gel electrophoresis, 3 µl of PCR product was placed in 2% agarose gels stained with ethidium bromide. Electrophoresis was carried out for 43 min at 90 V, 200 mA, 20 W.

#### Targeted breakpoint

We targeted the breakpoint site of an elimination junction for which we had bioinformatic evidence for a ‘CCTGA’, 3’ overhang (Fig. 4B). Originally identified in *M. belari* strain JU3154, we found the surrounding region was near-identical, and the overhanging sequence perfectly conserved, in *M. belari* strain JU2817, our focal strain for this species. We designed primers and linkers for the region on scaffold_19 of the genome assembly for *M. belari* JU2817, between positions 5425648 and 5426749.

The names and sequences of PCR primers and linkers used are provided in Table S3. We first validated the elimination junction by amplifying the region spanning the elimination junction in entire worms, and checking that this region did not amplify in dissected heads - an approach similar to the head-body PCR described above. For this we used primers R2 and E2.

To test for the presence of embryos undergoing elimination, we used primers on the eliminated side together with a primer corresponding to the ‘CCTGA’ overhang plus telomeric sequence. Amplifying this product corresponds to amplifying the eliminated fragment repaired with *de novo* telomeric repeats. This intermediate should only be present in eliminating embryos, as it is degraded by the ∼32-cell stage (30). This corresponds to the ‘Em’ PCR condition described above. For this, we used primers T1 and E1 for the first PCR, and T1-E2 for the nested PCR.

As a control for LMPCR, we used the *Eco*RI restriction enzyme. We amplified a PCR fragment spanning the targeted region using primers R1 and E1, in a single adult worm lysed as described in the section ‘head-body PCR’ above. As double-stranded linkers for ligation, we used either *Eco*RI_R_5p_4bp mixed with L, for the 4 base 5’ overhang, or EcoRI_R_3p_4bp mixed with the reverse complement of L, for the 4 base 3’ overhang. In both cases the first PCR was performed using R1 and L, and the nested PCR using R2 and L. Results are shown in Fig. S10.

To probe the retained-side cleaved junction, we first tested the postulated 5bp 3’ overhang. We ligated a double-stranded linker made of R_L_3p_5bp mixed with the reverse-complement of L, first PCR with R1 and L, nested PCR with R2 and L. The results are shown in Fig. S11. We also used a different linker sequence, L2, to replicate our results. To amplify this, we used a double-stranded linker made of R_L2_3p_5bp and the reverse complement of L2, first PCR with R1 and L2, nested PCR with R2 and L2. Finally, to test whether the 5 base 5’ overhang exists at the targeted breakpoint, we used a double-stranded linker made of R_L3_5p_5bp and a third linker sequence L3. To amplify, first PCR with R1 and L3, nested PCR with R2 and L3. The results with L2 and L3 are shown in Fig. 4D.

### SFE occurrences in genomes

We mapped occurrences of SFEs in genomes using custom code available with this paper: see data availability section. To test whether SFE occurrences correlated with occurrences of Transposable Elements (TEs), we ran Earl Grey v6.3.3 (72) on each of our assembled genomes. After mapping out all occurrences of the *Mesorhabditis* SFE in the germline genome, we noticed that some of them occurred in regions annotated as ‘Satellite’ or ‘Simple repeat’ by Earl Grey.. To systematically identify these, we ran Tandem Repeats Finder (trf) v4.10.0-rc.2 (73) (2 7 7 80 10 50 2000 -h -ngs) on all of our SFE occurrences. We defined satellite arrays as satellites with at least two copies collectively covering >=20 bases of a SFE, and whose adjacent copies were all matching the consensus satellite copy at >=70% identity. We then defined an SFE occurrence as occurring inside a satellite array if it was covered >=50% by a satellite array.

Across our four analysed genomes, we found a total of 301 SFE occurrences overlapping satellite arrays, out of all 2838 SFE occurrences. None of these had any breakpoint support, as measured using delfies. By contrast, 7.4% of the remaining 2537 occurrences had breakpoint support. In addition, 210 of the SFE occurrences overlapping satellite arrays were located inside a single contiguous region on scaffold 8 of the *M. spiculigera* genome. We thus hypothesised that SFEs inside satellite arrays do not represent true ‘cleavable targets’ during PDE, and discarded them from all subsequent analyses: SFE variants in the retained compartment, cleavage in the eliminated compartment and duplication patterns compared to random expectations.

### Cleavage in the eliminated compartment

For this analysis, we only included perfect copies of the consensus SFE, i.e. with zero sequence variation in the two 8 bp motifs. We considered including SFE copies with variants that are found tolerated at junctions. For example, including also SFE copies with a ‘C>T’ substitution at position 1 in the motif and SFE copies with a ‘A>G’ substitution at position 6, we have 49 additional copies in the *M. belari* genome, 34 in *M. paucipapillata*, 5 in *M. monhystera* and 17 in *M. spiculigera*. Some of these copies had breakpoint support (5 in *M. belari*, 1 in *M. paucipapillata*, 2 in *M. monhystera*, 4 in *M. spiculigera*). However, we preferred being conservative, as these substitutions are also sometimes found in inactive SFEs (Fig. 5C). For this analysis, we also included perfect occurrences of ‘Multi-variant SFE 1’ for *M. belari* and *M. paucipapillata*, as they are never found mutated at the junctions and are never found unmutated in the retained compartment (Fig. S21). Together, these SFE copies form the set of ‘cleavable SFEs’ during PDE. Across our genome assemblies, we found 51 eliminated regions containing at least one cleavable SFE in *M. belari*, 51 in *M. paucipapillata*, 15 in *M. monhystera* and 9 in *M. spiculigera*.

For each of our genomes, we computed the distribution of observed distances between all cleavable SFEs in the eliminated compartment. Assuming these are all cleaved during PDE, this gives an estimation of the distribution of the sizes of the eliminated fragments during PDE. Our estimation is imperfect, as our germline assemblies are not telomere-to-telomere. We identified three sources of potential bias due to incomplete assembly. One is eliminated regions of the assembly (entire scaffolds or portions of scaffolds) containing no cleavable SFEs. As we do not know whether these are fully assembled, and thus if the true regions contain cleavable SFEs, we discarded them from our analysis. This likely did not bias our analysis as it mostly removed small fragments: the median size of eliminated regions with no cleavable SFEs is 92 kb in *M. belari*, 50 kb in *M. paucipapillata*, 70 kb in *M. monhystera* and 31 kb in *M. spiculigera*. These values are close to or smaller than the median size of the remaining eliminated fragments (i.e., those containing cleavable SFEs) assuming they are all cleaved (Fig. S14).

Another source of potential bias is scaffold extremities. As these may be joined with other assembled scaffold extremities on true germline chromosomes, including them may underestimate the true sizes of eliminated blocks. To test for this, we computed the distance distributions using only assembled regions located between two contiguous cleavable SFEs, i.e. excluding scaffold extremities. If blocks at scaffold extremities are biased for being small, the resulting distance distributions should have a larger N50 when excluding them from the analysis. We instead found the N50s were smaller, across all our genomes, and thus included scaffold extremities in our analysis. Finally, a third source of bias concerns breakpoint support. For each cleavable SFE, we recorded whether it had PDE breakpoint support, using delfies. We wondered whether cleavable SFEs located near junctions were more likely to have breakpoint support than those located more distantly, due either to ease of assembly or to a bias towards cleavage of SFEs located nearby junctions during PDE. We found that cleavable SFEs with and without breakpoint support did not differ in terms of their distance to elimination junctions (Fig. S22), and so included all cleavable SFEs in our analysis.

### SFE-like occurrences in genomes

To map the expected and observed occurrences of all SFE-like patterns in genomes, we first counted the occurrences of all possible k-mers of size 8, called 8-mers, in the genomes. Specifically, and to account for the degeneracy that is found in the consensus SFE (Fig. 3C), we let *k_li_* be the count of what we call a left-gapped 7-mer in a genome. We define a left-gapped 7-mer as an 8-mer matching the following regular expression pattern: [*ACTG*]. [*ACTG*]{6}. The subscript *i* denotes the ith possible such 8-mer, out of all 4^7^such 8-mers. By this definition the left motif in the consensus SFE is one left-gapped 7-mer. Similarly, we let *k_ri_* be the count of the ith right-gapped 7-mer, defined as an 8-mer matching the regular expression pattern [*ACTG*]{6}. [*ACTG*], and the right motif in the consensus SFE is a right-gapped 7-mer.

The total count of gapped 7-mers in a genome *T* is 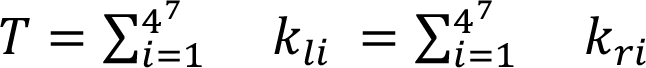. Note that this is simply the count of all 8-mers in a genome, i.e. *T* = |*g*| − 7 where *g* is the genome expressed as a contiguous sequence of nucleotides.

For each gapped 7-mer, we define its relative frequency as *f*(*k_i_*) = *k_i_* / *T* , which applies equally to left- and right-gapped 7-mer. Finally, we define the function *R* as providing the reverse-complement of a gapped 7-mer, that we denote as: *R*(*k_li_*) = *k_li_*′ . Then, we note the observed count *O*_j_(*k_li_*. *k_li_*′) as the number of occurrences in a genome of the gapped 7-mer *k_li_* and its reverse-complement *k_li_*′ occurring at a distance of *j* nucleotides from each other.

The expectation for these counts is then:

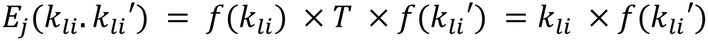

*k_li_*′ can simply be computed by taking *f*(*k_ri_*) | *R*(*k_ri_*) = *k_li_* .

In other words, the expectation is simply the count of a given gapped 7-mer in a genome multiplied by the relative frequency of its reverse-complement in the genome. The latter can be interpreted as the probability, at any given position where one copy of the gapped 7-mer is found, to find its reverse-complement at a given position away from it. The expectation thus does not depend on the pair distance *j* and is flat.

For all four species in this study, we found that the observed counts *O*_j_ for the consensus SFE are much higher than their expectation *E*_j_ specifically for the distances *j* ∈ {63,64,65}, while they are near the expectation outside of this range (Fig. 6A). To identify any other 8-mer pairs with similar properties, we defined the following *ad hoc* criteria:

-Observed/expected ratio 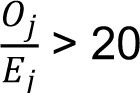 for *j* ∈ {63,64,65}

-Minimum count of the 8-mer pair > 10 for *j* ∈ {63,64,65}

-Observed/expected ratio 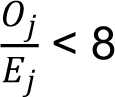 for *j* ∈ {61, 62, 66,67}

In other words, we looked for 8-mer pairs with a count above 10 at the consensus SFE conserved distances, with a high observed/expected ratio at these distances, and a lower observed/expected ratio just outside the conserved distances.

Besides the consensus SFE, we found an additional seven 8-mer pairs satisfying these criteria. However, these satisfied all criteria for only three of our four studied species, while the consensus SFE was the only 8-mer satisfying these criteria in all four studied species (Fig. S17).

## Reproducibility

Analyses were performed using Nextflow workflows (74), with individual analysis steps run using Charliecloud containers (75) or Conda environments built from Bioconda (76). All used tools are thus publicly available via Bioconda. The workflows and their configuration and analysis code supporting this work are publicly available at https://doi.org/10.5281/zenodo.23053334.

## Data Availability

The four focal genomes assembled for this study, and the raw sequencing data for *M. monhystera* JU2855, have been deposited on the ENA under project accession xx. For the three remaining genomes, the raw data were already available under the following ENA accessions:

- *M. belari* JU2817 PacBio HiFi: ERR13951181, Illumina Hi-C: ERR11582715

- *M. paucipapillata* JU3003 PacBio HiFi: xx, Illumina Hi-C xx

- *M. spiculigera* AF72 PacBio HiFi: ERR13433206, Illumina Hi-C ERR11582716

Sequence files, data tables and all code underlying the analyses and figures in the paper are publicly available at https://doi.org/10.5281/zenodo.23053334.

## Acknowledgements

For computing, we gratefully acknowledge the resources of the HPC at ENS de Lyon, managed by the Pôle Scientifique de Modélisation Numérique (77), on which all workflows were deployed and run. We also acknowledge the sequencing platform MGX (Montpellier).

We also thank Rita Rebollo, Marie Fablet, and Tobias Baril for productive discussions.

## Author Contributions

Conceptualisation: B.L., L.S., Mark B., M.D.

Data Curation: B.L., L.S.

Funding acquisition: B.L., L.D., M.D.

Investigation: B.L., C.L., E.W., A.L.

Methodology: B.L., C.L., E.W.,

Mireille B., L.D., M.D.

Software: B.L., L.S.

Visualisation: B.L., L.D., M.D.

Resources: M.K., Mark B., M.D.

Supervision: B.L., L.S., Mark B., M.D.

Writing - original draft: B.L., L.D., M.D.

Writing - review & editing: B.L., L.S.,

Mireille B., Mark B., L.D., M.D.

