## Supplementary materials for "A highly constrained and repeated motif mediates programmed DNA elimination in *Mesorhabditis* nematodes"

### Supplementary Materials for paper: ‘A highly constrained and repeated motif mediates programmed DNA elimination in *Mesorhabditis* nematodes’

**Table S1: PCR primers for elimination junction validation by head-body PCR.**

| Strain | Targeted junction | Primer forward (R1) | primer reverse (R2) | primer reverse (E1) | Fragment sizes (bp): retained; eliminated | # worms with PDE breakpoint/# worms tested |
|---|---|---|---|---|---|---|
| AF72 | scaffold_2:201005-202006 | ATGGCGCTTCTGAAAGATGT | CCTCCACGGTTTGCTTTTT | GACCCAGAAGAAGCCATTGA | 152; 524 | 12/12 |
| AF72 | scaffold_1:730795-731796 | GCTGTCGAGGTGGAACAAGT | GATTGTCACCCGATTGGCTA | GTGCTCCGTCCAAGAAGGTA | 151; 536 | 6/6 |
| AF72 | scaffold_14:203103-204104 | GGCGCTGATGTTTCGTTAAT | TTTCACTCATGTGCCTCGAT | AGGAAGCCTTTTGACCCAAT | 172; 506 | 1/1 |
| JU2817 | scaffold_10:7014403-7015404 | TGCCTAATACACCGGAGACC | TCCATTCCCCGAAATTAGAA | CCCAAACTGTGACCGATTTC | 254; 684 | 5/5 |
| JU2817 | scaffold_4:9461059-9462060 | TCAGGAGAGGGCGATCTAAA | GTAGGGGCAAAGGAAACGA | CTGGGTTAACATCCGGTTTG | 200; 638 | 5/5 |
| JU2817 | scaffold_2:458092-459093 | GCTTTCTGCCAATAGGTGGT | TCAGAGGAGAGCATCACAACA | AAAGTTCTGTGTGGGCTGTAAA | 254; 616 | 4/4 |
| JU2817 | scaffold_17:6042049-6043050 | GCGTACTCCCACTTGAAACG | CCGAAACCAGTCTTTCAACC | AGGGTGCGTTTGAGAATTTG | 234; 611 | 3/3 |
| JU2817 | scaffold_21:4782707-4783708 | AGATCATCTGCGAGCGTCTT | TGAACCCGTCAGATACCACA | TACCCGTTGGTCCCAATAAA | 250; 639 | 3/3 |
| JU2817 | scaffold_17:2222995-2223996 | TTGATGAAGAACGTGCAACC | GTTCATACGCGCAGAGTTCA | TCGTTCTTTCGGGTAACTGG | 248; 643 | 5/5 |
| JU2817 | scaffold_9:365687-366688 | TGATCTCATTGGGTTTTTGCT | AGAAACGGGCAAAGATTGG | GTCAAGGCTAAAAGGCACCA | 259; 664 | 3/3 |
| JU2817 | **scaffold_9:345897-346977** | TCGACCCTTTTCTTTTGAGCA | CGCGGGCTATCCTCTTCTTT | AATCCCCGACCTCTAGCACT | 315; 786 | 0/6 |
| JU2817 | scaffold_1:261253-262254 | TTTTTGATACCGGGCAAAAC | CGCGATTTGGTTTTTGATTT | TGAAGGAATTCATCTCAAACCA | 253; 624 | 3/3 |
| JU2817 | **scaffold_1:189537-18** | AAACGAAACATGGGCAG | CGCAAAATGAAACCGA | TCAAAATCGACATCCAAG | 347; 785 | 8/8 |

| | | | | |
|---|---|---|---|---|
| | **9617** | AAC | GATT | CA |

The first column gives the strain in which the elimination junction is found: JU2817, *M. belari*, AF72, *M. spiculigera*. Coordinates of the junction are then provided, followed by three primer sequences used for two PCR reactions: one with ‘R1 + R2’ to amplify the retained side, and one with ‘R1 + E1’ to amplify the eliminated side (see Methods and Fig. S2). To the right, the size of the expected amplicons is provided. The last column gives the number of tested worms where a PDE breakpoint was validated, over the total number of tested worms. The targeted junctions marked in bold are locations that were tested for being used as ‘alternative’ breakpoint sites in CRISPR mutant lines for which the wild-type elimination junction (whose location is marked just one row above in the table) was no longer cleaved during PDE (see Methods for details). The ‘alternative’ breakpoint site on scaffold_9 was not cleaved in mutants, consistent with the SFE at this location having a variant that is never observed at elimination junctions, while the ‘alternative’ breakpoint site on scaffold_1 was cleaved in mutants; consistently, the SFE at this location has no variation in its 8bp motifs.

**Table S2: single guide RNAs (sgRNAs) and mutant lines obtained by CRISPR in *M. belari* JU2817.**

| Target | Used Cas protein | Used guides (sgRNAs); two guides used per targeted junction. Only crRNA shown, not tracrRNA. | Mutant line obtained | # mutant worms with PDE breakpoint/# worms tested |
|---|---|---|---|---|
| SFE: scaffold_9:366150-366230 (Fig. 3D, mutant 1) | Cas 9 | GCAGUUAAUUUUCAAUGUCG and CGCCCUUCCAACGCCCUCAA | 5scaf9-21: T->C substitution at position 1 + T->G substitution at position 4 in retained-side motif + 3 substitutions in the 64 bp between the 8 bp motifs. Homozygous mutant. | 5/25 |
| SFE: scaffold_9:366150-366230 (Fig. 3D, mutant 2) | Cas 9 | GCAGUUAAUUUUCAAUGUCG and CGCCCUUCCAACGCCCUCAA | 5scaf9-3: 8 bp inserted in the 64 bp between the 8 bp motifs + 3 substitutions in the 64 bp between the 8 bp motifs. Homozygous mutant. | 0/10 |
| SFE: scaffold_9:366150-366230 (Fig. 3D, mutant 3) | Cas 9 | CGCCCUUCCAACGCCCUCAA and CAUGGUCAACGCAUUAAAGG | 5scaf9-8: 6 bp deleted from the 64 bp between the 8 bp motifs + 2 bp inserted in the 64 bp between the 8 bp motifs. In total, 4 fewer nucleotides in between the 8 bp motifs. Heterozygous mutant. | 0/6 |
| SFE: scaffold_9:366150-366230 (Not shown in Fig. 3D) | Cas 9 | CGCCCUUCCAACGCCCUCAA and CAUGGUCAACGCAUUAAAGG | 5scaf9-2: 10 bp deleted from the 64 bp between the 8 bp motifs + 2 substitutions in the 64 bp between the 8 bp motifs. Heterozygous mutant. | 0/7 |
| SFE: scaffold_1:261717 -261797 (Fig. 3D, mutant 4) | Cas 12 | UAAUUUCUACUAAGUGUAGAUGAGAACACCAACUGCGCCUUU and UAAUUUCUACUAAGUGUAGAUUGCACUAAUGGGAAUCCCUCA | 5scaf1-2: deletion of the terminal nucleotide of the eliminated-side motif + 31 subsequent nucleotides. | 0/8 |
| SFE: scaffold_1:261717 -261797 (Fig. 3D, mutant 5) | Cas 12 | UAAUUUCUACUAAGUGUAGAUUGCACUAAUGGGAAUCCCUCA and UAAUUUCUACUAAGUGUAGAUGAGAACACCAACUGCGCCUU | 5scaf1-108: deletion of the entire retained-side motif as part of a block of 84 deleted bp + 7 substitutions. Heterozygous mutant. | 0/6 |
| *unc-22*: scaffold_13: 3608627-3668805 | Cas 9 | GAGAGCUGCCGGAAAGCACG and UGGAGAGUACACAUGUGAGG | NA: Co-CRISPR phenotypic marker (twitcher) | NA |

| | | | | |
|---|---|---|---|---|
| *unc-22*: scaffold_13:3608627-3668805 | Cas 12 | UAAUUUCUACUAAGUGUAGAUCGGCAGCUCUCUCCCAUUUC<br>and<br>UAAUUUCUACUAAGUGUAGAUCCACCUCACAUGUGUACUCUC | NA: Co-CRISPR phenotypic marker (twitcher) | NA |

**Table S3: primers and linkers used for LMPCR in *M. belari* JU2817.**

| Oligo name | Sequence 5’-3’ | Usage |
| --- | --- | --- |
| R1 | ATGTCTAACTCTCAAAAGCGTGG | Retained-side primer, first PCR |
| E1 | TCAACTTAGGGTGGGTTTCATT | Eliminated-side primer, first PCR |
| R2 | GGAAGCTTTAGTGGATGATTCTG | Retained-side primer, nested PCR |
| E2 | GTTATAGACCGTCAAAGTTGGC | Eliminated-side primer, nested PCR |
| T1 | CCTAAGCCTAAGCCTGAATAAC | Telomere addition on the eliminated side |
| L | ATACTCTCTCCTTCAGCAACAG | Linker 1 |
| L2 | TAATCGACCTATCATTGACGCC | Linker 2 |
| L3 | CGCATCAGATGCACTCTATACC | Linker 3 |
| EcoRI_R_5p_4bp | AATTCTGTTGCTGAAGGAGAGAGTAT | EcoRI control, 5’ orientation |
| EcoRI_R_3p_4bp | ATACTCTCTCCTTCAGCAACAGAATT | EcoRI control, 3’ orientation |
| R_L_3p_5bp | ATACTCTCTCCTTCAGCAACAGTCAGG | Retained-side, 3’, 5bp overhang, Linker L |
| R_L2_3p_5bp | TAATCGACCTATCATTGACGCCTCAGG | Retained-side, 3’, 5bp overhang, Linker L2 |
| R_L3_5p_5bp | CCTGAGGTATAGAGTGCATCTGATGCG | Retained-side, 5’, 5bp overhang, Linker L3 |

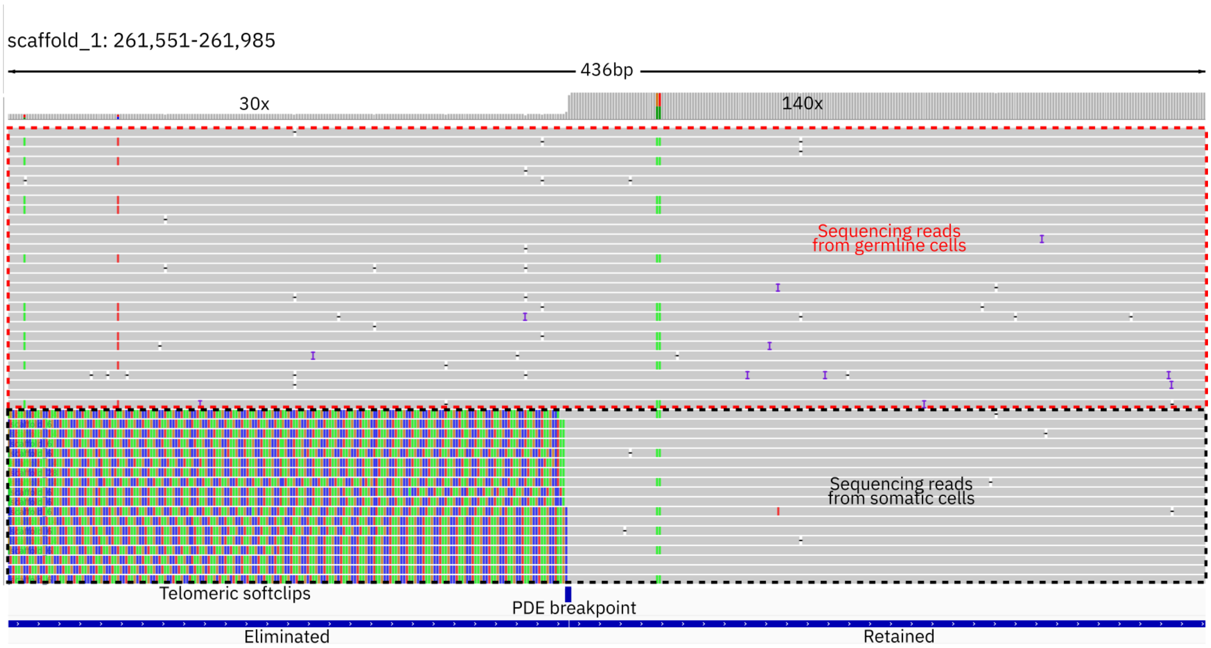

**Fig. S1: Example elimination junction in the *M. belari* JU2817 genome.** A 436bp region from scaffold_1 of the *M. belari* JU2817 genome assembly is shown in IGV (68). Aligned sequencing reads, from a HiFi library that was used to assemble the genome, are shown as horizontal rectangles. Above, vertical rectangles show the number of aligned reads. A sharp drop in aligned reads occurs, together with the appearance of soft-clipped sequences, marked as repeated green/blue rectangles in the lower-left part of the Figure. The repeats do not appear in phase as the first added repeat unit displays some variability (see Fig. S4). Their sequence corresponds to the telomeric sequence in nematodes, ‘TTAGGC’. These reads come from somatic chromosomes that have been cleaved during PDE, and healed by *de novo* telomere addition. Above these reads, reads containing sequences fully aligned to the genome are shown; these reads come from germline chromosomes that have not undergone PDE.

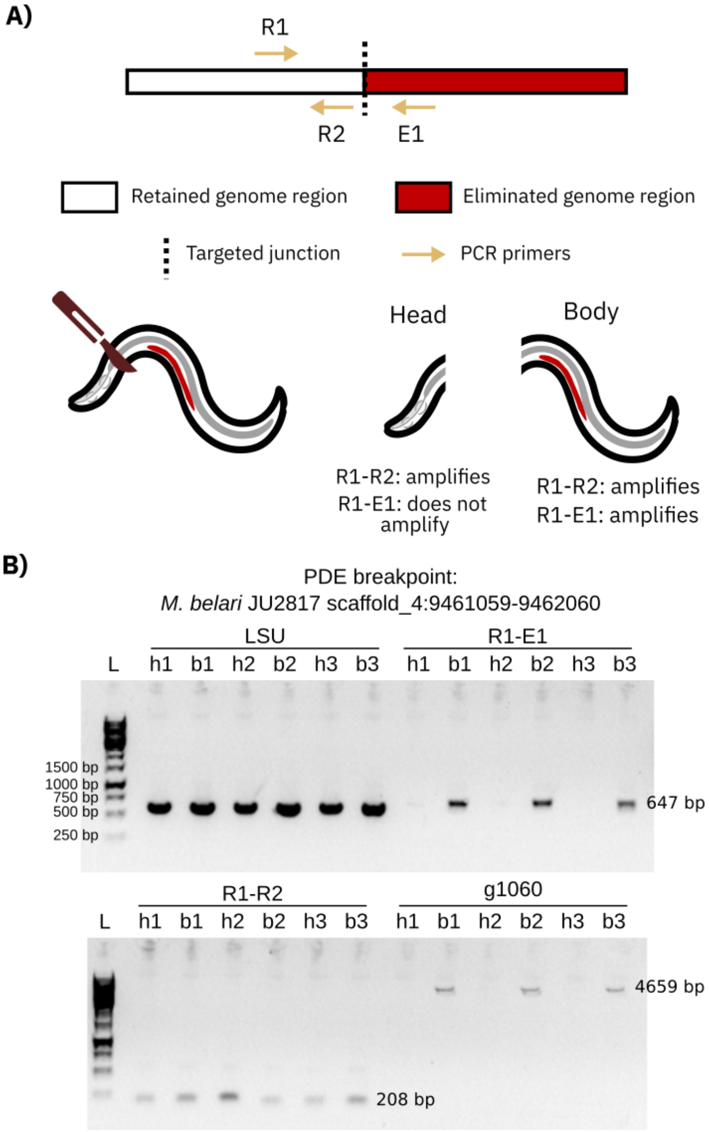

**Fig. S2: PDE breakpoint validation using PCR.**

**A.** Experimental design for breakpoint validation. For a given junction to probe, two PCR primer pairs are used: R1-E1 amplifies the region surrounding the breakpoint, and R1-R2 amplifies the retained region only. Individual worms are then dissected in two parts: the head, containing somatic tissue only, and the body, containing both somatic and germline tissues. In the body, both primer pairs should amplify, while in the head, only R1-R2 should amplify and not R1-E1, confirming that the eliminated region has been lost.

**B.** Example results of head-body PCRs for one targeted PDE breakpoint in *M. belari* JU2817. The results for three individual worms are shown, with ‘h1’ indicating the head of individual 1, b1 the body of individual 1, etc. ‘L’ is the ladder. Amplification of LSU, the large ribosomal rDNA subunit, was used as a control that DNA is present in the wells. ‘g1060’ refers to a known eliminated region and was used as a control for proper tissue dissection. As expected for an eliminated region, it amplifies only in the body of all three individuals. As expected, ‘R1-R2’, the primer pair that targets the retained side of this elimination junction, amplifies in both head and body, while ‘R1-E1’, the primer pair that also includes a segment of eliminated DNA, amplifies only in the body. These results confirm the targeted region is a PDE breakpoint in all three tested individuals. For the list of all targeted breakpoints, and number of biological replicates, see Table S1.

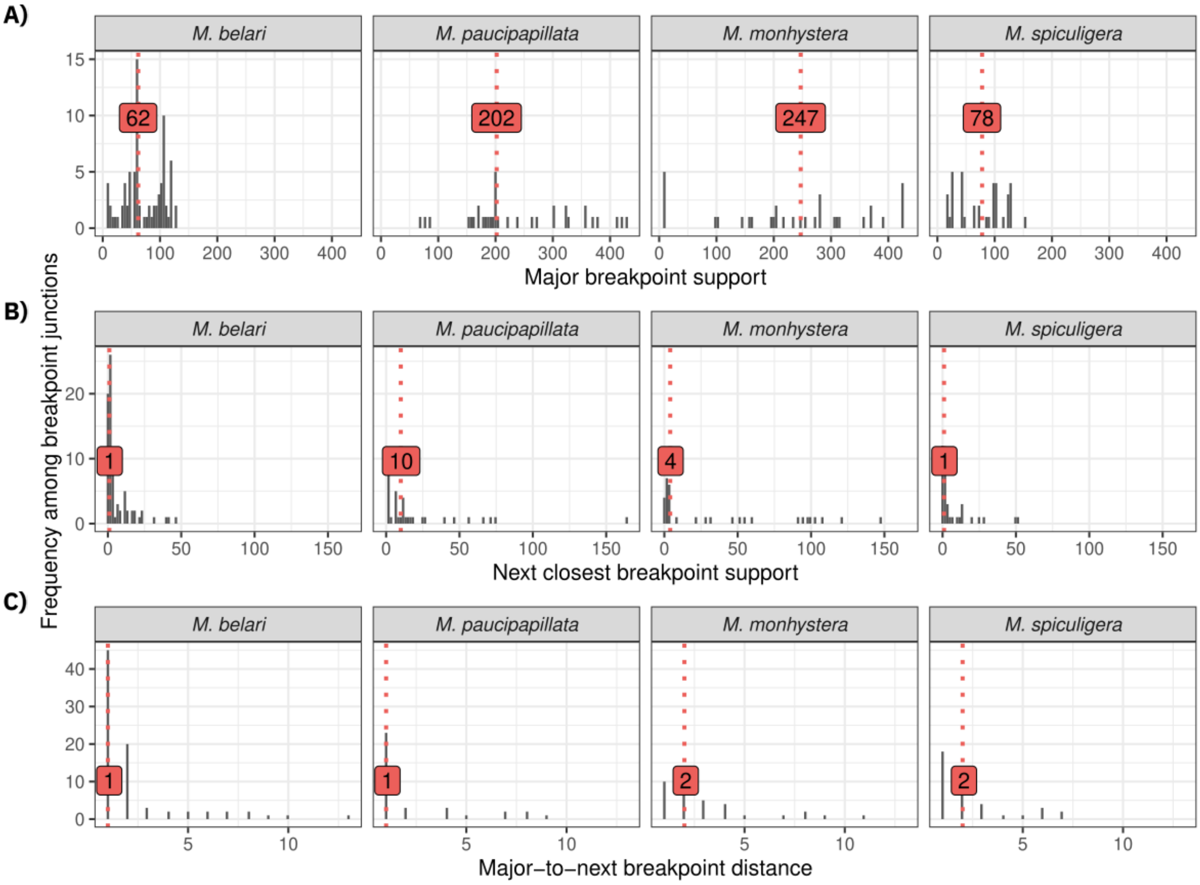

**Fig. S3: Quantification of the precision of telomere addition at elimination junctions.**
For each species (vertical panels), and across all elimination junctions (y-axis), three metrics are shown:
**A.** the number of breakpoint-supporting reads at the position where the largest number of such reads was found
**B.** the number of breakpoint-supporting reads at the position with the next-closest number of breakpoint-supporting reads
**C.** and the distance in base pairs between the major position and that next-best position (lower panel).
In each plot, the vertical red dotted line shows the median, whose value is given by the text in the red box.

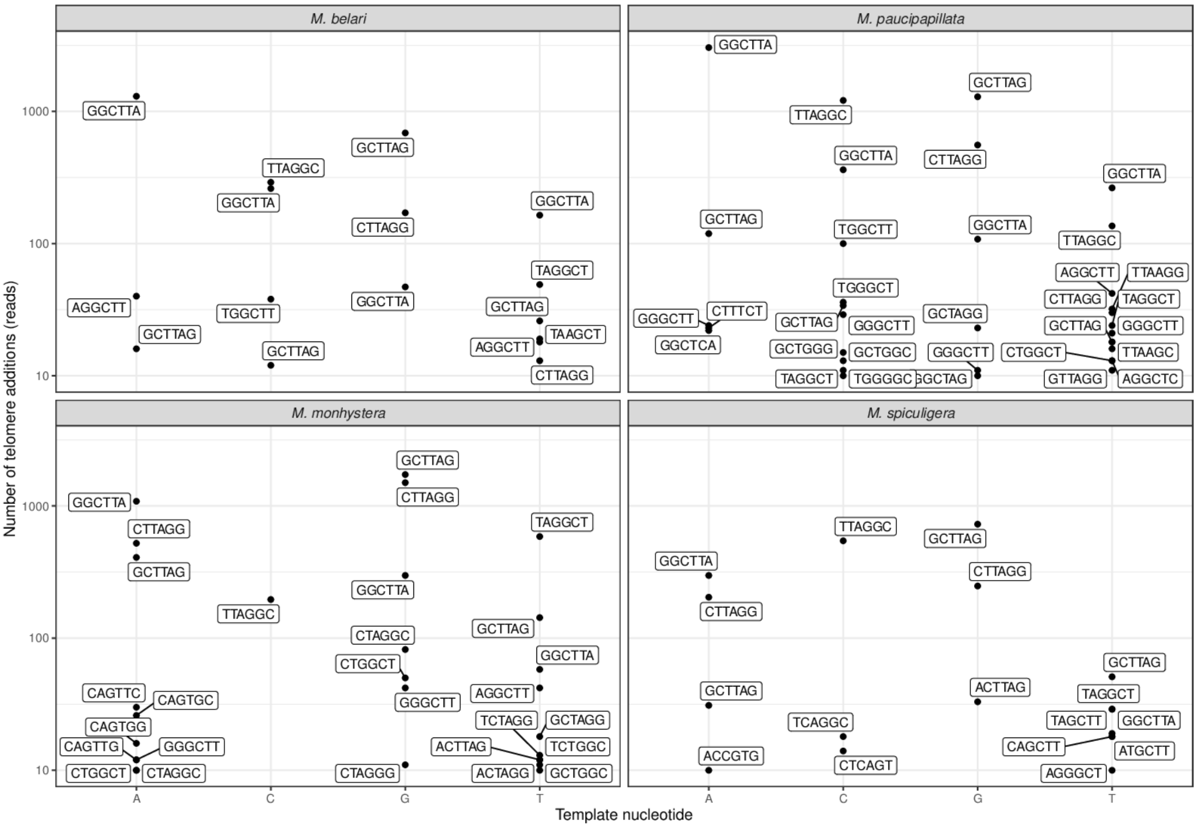

**Fig. S4: Telomere addition patterns at junctions.**
For each of the four species, shown as panels, the number of telomere additions (y-axis) is shown for each of the four possible nucleotides found just prior to telomere addition, on the retained fragments. All junctions have been collapsed together; and the number of telomere additions is shown as the number of reads containing somatic telomeres, as detected by delfies. Each dot shows the different first 6 bp of the telomere array that was added. Across all four species, the most common pattern is completion of ‘GGCTTA’ in this specific order: ‘A’ is completed by ‘GGCTTA’, ‘C’ by ‘TTAGGC’, ‘G’ by ‘GCTTAG’ and ‘T’, while more variable, also by a G-rich motif.

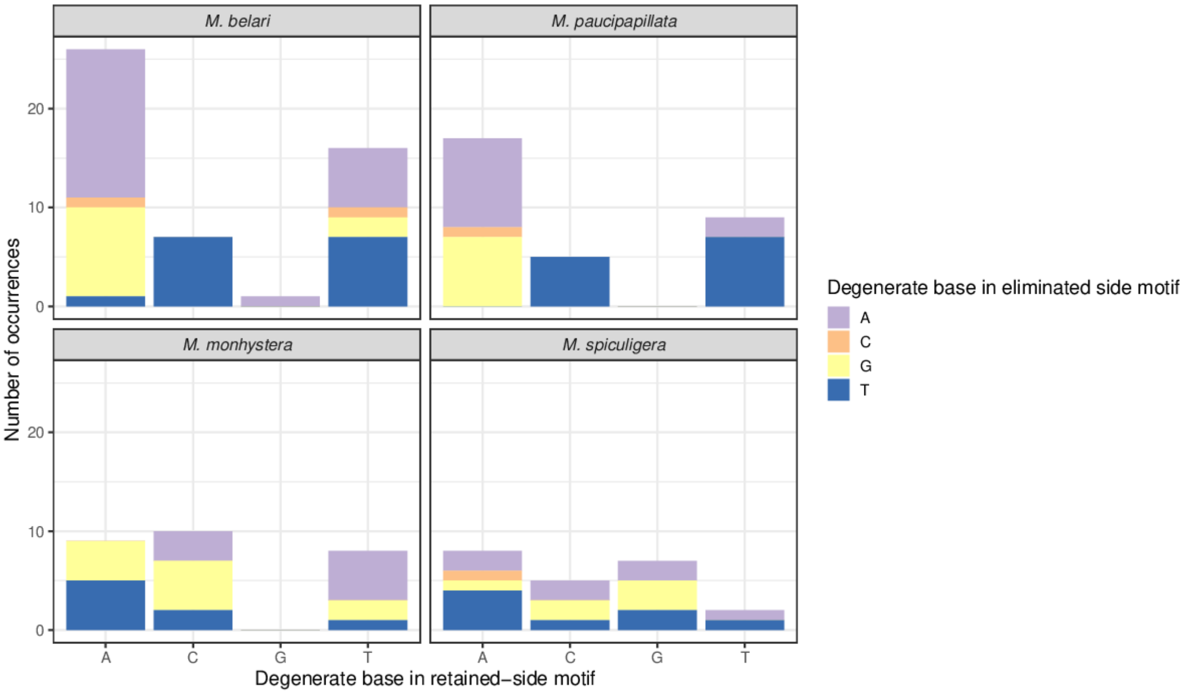

**Fig. S5: Analysis of nucleotide occurrence patterns at the degenerate position in the *Mesorhabditis* SFE**. The second position of the *Mesorhabditis* SFE is highly degenerate (Fig. 2B). Here, we show which nucleotide base occurs at this position across all junctions, on the retained-side motif (x-axis), and the count of nucleotide bases occurring at the corresponding degenerate position on the eliminated-side motif (y-axis, coloured bars). As the two motif occurrences are reverse-complementary, the eliminated-side degenerate position is at the seventh position on the ‘+’ genomic strand, and at the second position on the opposite strand (Fig. 3C). Across all four species, most bases occur at the degenerate positions, and the two degenerate bases are not reverse-complementary.

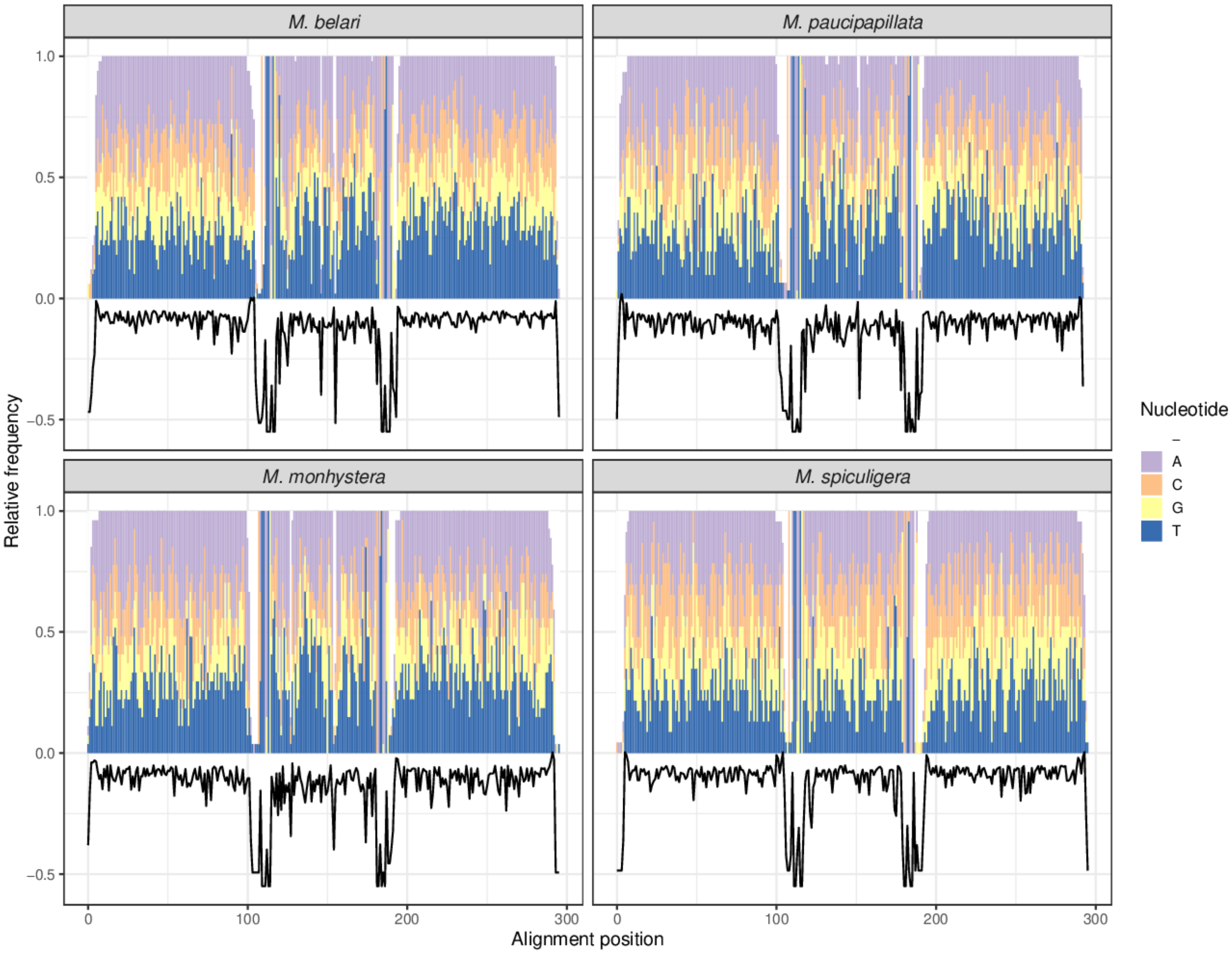

**FIg. S6: Nucleotide compositions in and around elimination junctions**. For each species, the sequence of all elimination junctions was extracted, taking the two conserved motifs and the intervening sequence, plus 100bp nucleotides before and after the two conserved motifs. These were aligned to obtain a multiple-sequence alignment (see Methods), and the nucleotide compositions at each aligned position were tallied. The top part of each panel shows the relative frequency of the four nucleotides (y-axis) with coloured bars, plus alignment gaps shown as white. The lower part of each panel shows the Shannon entropy at each position, scaled by a constant factor for illustrative purposes. The Shannon entropy $S$ is defined as $S = -\sum_{x \in X} p(x) log p(x)$ where $X = \{A, C, G, T, -\}$ denotes the space of all four nucleotides plus the gap character ‘-’ and $p(x)$ the relative frequency of element $x$ at a given position. In the figure, $S$’ is shown where $S' = S/4 - 0.55$, so that the values do not overlap the relative frequencies shown above. The lower the entropy, the less variability is observed at a given position. Two troughs of entropy are observed per species, corresponding to the conserved motifs. In addition, many sequence gaps are found just before the conserved motifs, and are due to our alignment process (see Methods). Upstream and downstream of these troughs - i.e., of the conserved motifs - any nucleotide can occur.

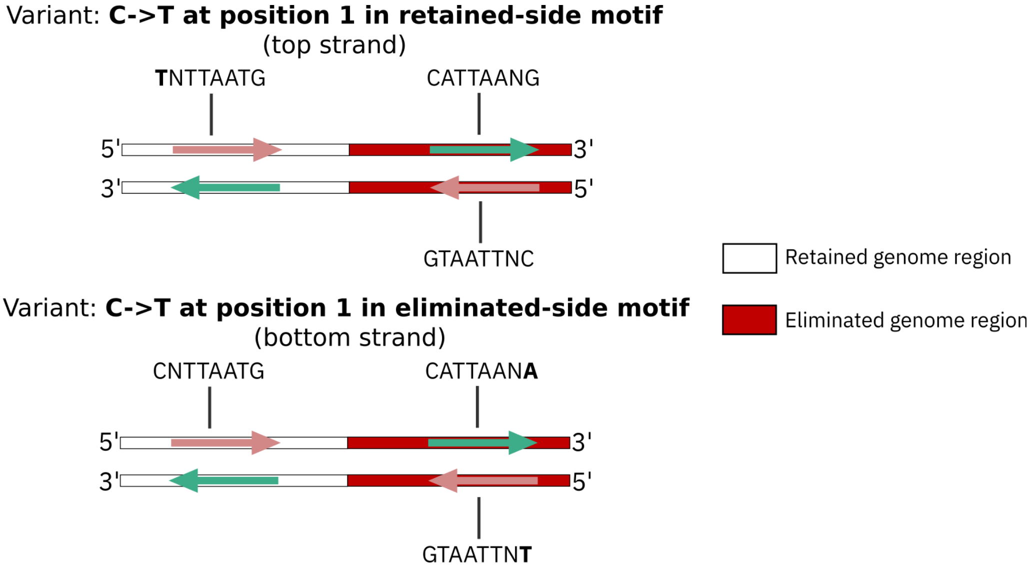

**Fig. S7: Definition of mirror variants in SFEs.**
Because the *Mesorhabditis* consensus SFE consists of two identical 8 bp motifs occurring on two different strands, the two motifs are reverse-complementarity on the same strand. We define the same variants on the two motifs as being ‘mirror’ variants of each other. As an example, a ‘C>T’ substitution at the first position of the motif on the retained side (upper part of the Figure) is the ‘mirror’ variant of a ‘C>T’ substitution at the first position of the motif on the eliminated side, on the other strand (lower part of the Figure). If mirror variants occur on the same SFE, they would maintain reverse-complementarity between the two motifs on a given strand; however, they can also occur on different SFEs.

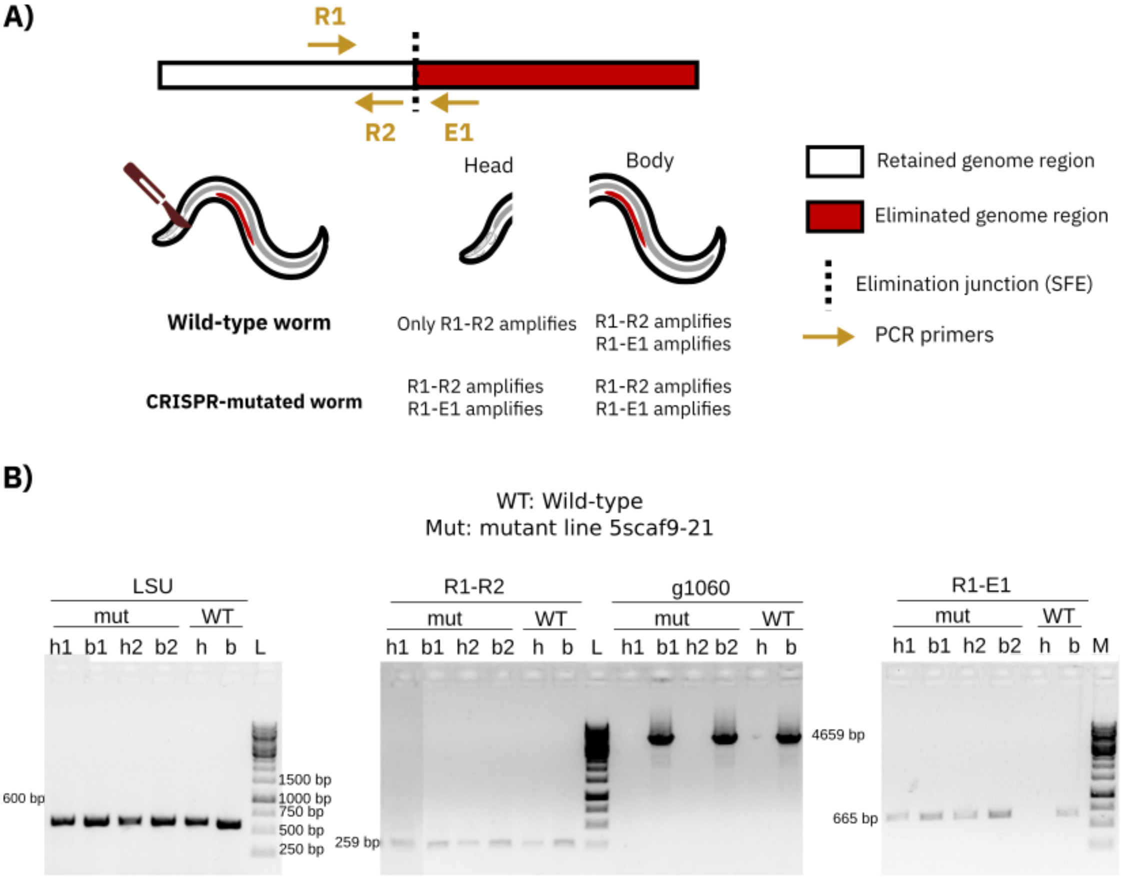

**Fig. S8: Inactivation of an elimination junction by CRISPR-based modification of a Sequence For Elimination (SFE).**

**A.** Schematic showing the expected patterns for head-body PCR on a wild-type worm versus on a worm whose SFE occurring at an elimination junction no longer induces cleavage during PDE. The primer pair ‘R1-R2’ should amplify in both head and body, in wild-type and mutant worms, as it targets a retained DNA fragment, present in both germline and somatic cells. Primer pair ‘R1-E1’, however, should amplify only in the body of wild-type worms, as it targets a partially-eliminated DNA fragment, present in the germline only (seen in the red in the body). In the CRISPR line, it should also amplify in the head if it is no longer eliminated.

**B.** Head-body results for the mutant line ‘5scaf9-21’ (See Methods and Table S2 for description of the mutant lines). On the left, a gel for PCR against the large ribosomal subunit, on one wild-type (‘WT’) and two mutant (‘mut’) worms is shown, with the ladder (‘L’) shown on the right. Throughout gels, ‘h1’ stands for head of individual 1, ‘b1’ body of individual 1, etc.. LSU, the large ribosomal rDNA subunit, was used as a control that DNA is present in the wells. In the middle, a gel showing amplification with the retained-side primer pair (‘R1-R2’) is shown; as expected, it amplifies in both the head and body of all individuals. The region ‘g1060’, a known eliminated region of DNA was also amplified, to check it only amplifies in the body, i.e. controlling for proper dissection. On the right, a gel showing amplification of the primer pairs against the partly-eliminated DNA is shown (‘R1-E1’). It does not amplify in the head of the wild-type individual, but does amplify in the head of the two CRISPR mutant individuals, indicating it is not targeted during PDE, becoming newly retained.

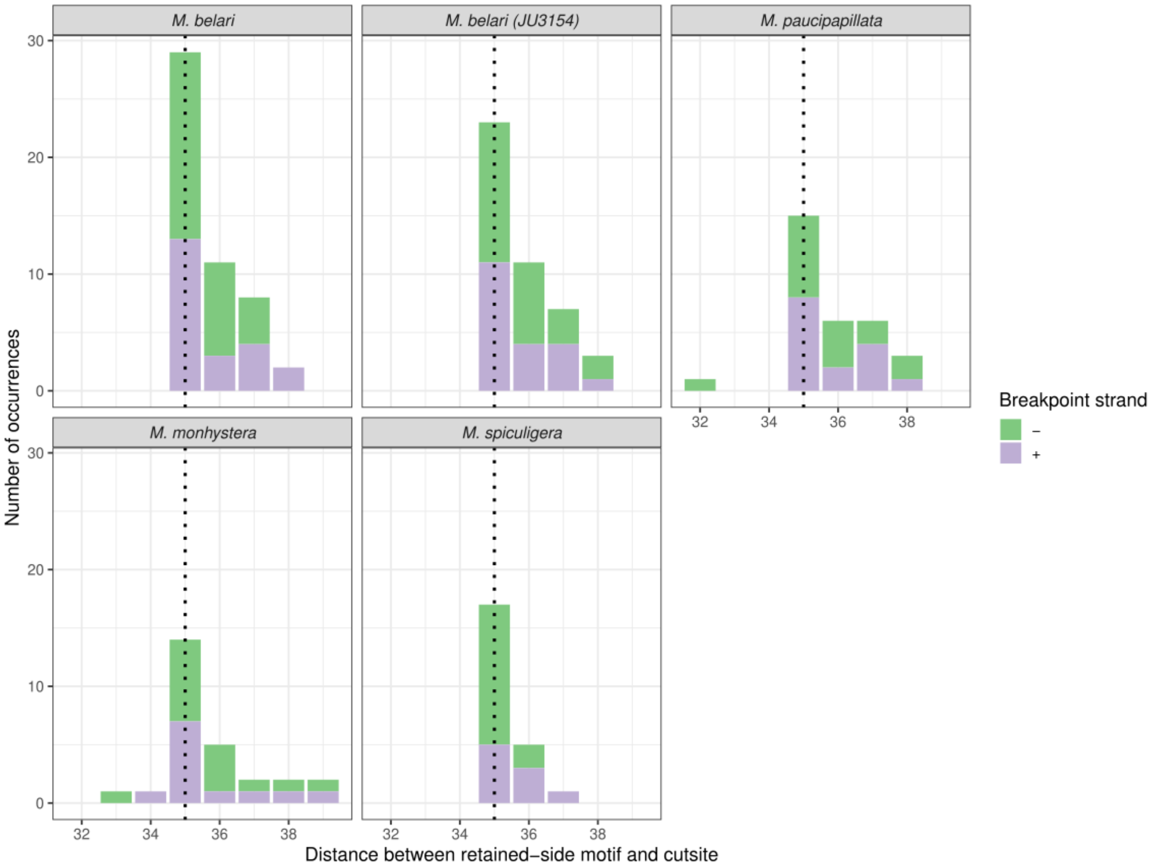

**Fig. S9: Distance distributions at elimination junctions.** For each species, shown in panels, the distance between the retained-side motif and the location of neo-telomere addition on the retained side fragments was measured (x-axis), and the counts of these distances across junction SFEs were tallied (y-axis). The vertical dotted line shows the location of the major distance peak in all genomes, at 35 bp.

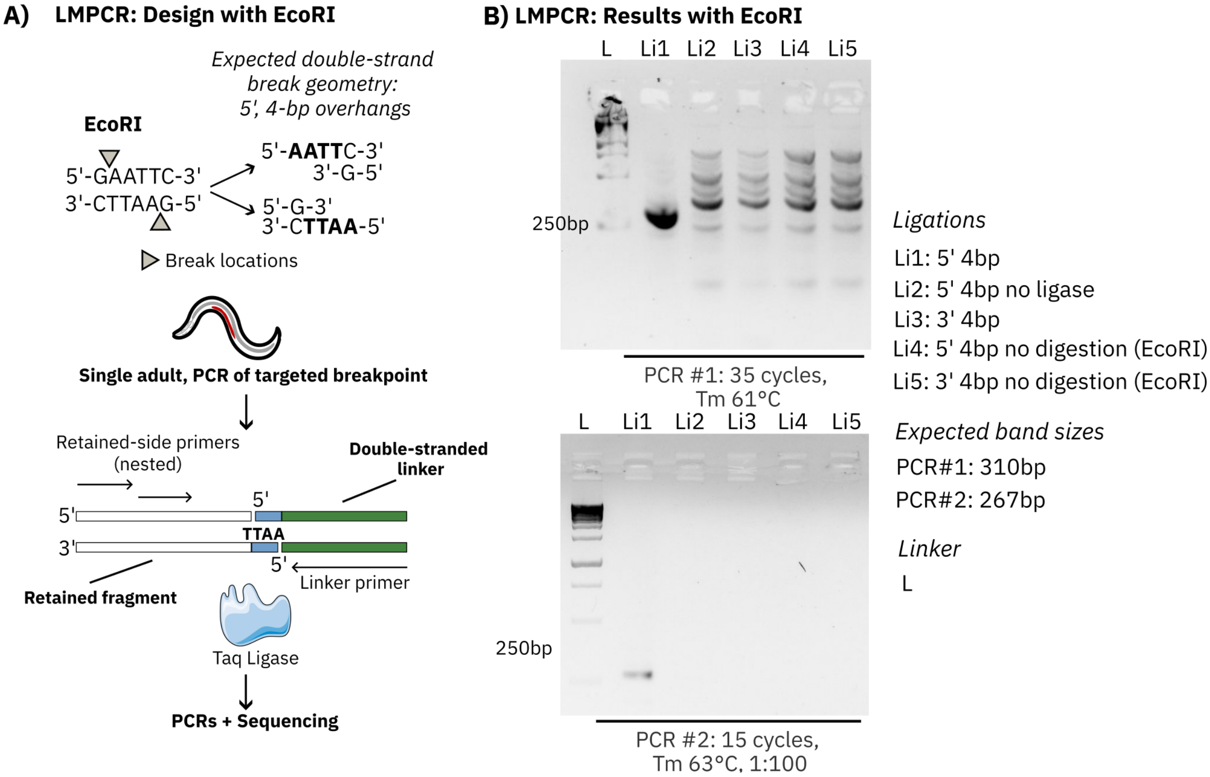

**Fig. S10: Ligation-Mediated PCR validation using EcoRI.**

**A.** To validate the LMPCR procedure, we performed PCR of the targeted breakpoint on a single adult worm. This product has a single restriction site for the restriction enzyme *Eco*RI, which is known to induce double-strand breaks (DSBs) with 5’ 4 base overhangs. To probe the DSBs, we introduced a double-stranded linker with a 5’ overhang complementary to the 5’ overhang induced by *Eco*RI. The linker is ligated with Taq Ligase, and two nested PCRs are performed.

**B.** The upper gel shows the results of the first PCR, with PCR conditions shown below the gel. Five ligations were performed, shown on the right, all with a single linker called L (see Methods for sequence). Li1: probing the 4 base 5’ overhang; Li2: same as Li1, but no Taq Ligase used; Li3: probing the 4 base 3’ overhang, which should not exist; Li4: Li1, but no *Eco*RI digestion; Li5: Li3 but no digestion. In the upper gel, only the Li1 condition amplifies a strong band at the expected size (310 bp). L is the size ladder. In the lower gel, a nested PCR of the products in the upper gel is shown, with PCR conditions indicated below the gel. 1:100 indicates a 1:100 dilution of the initial product. As expected, only the Li1 condition amplifies. The Li1 product was Sanger sequenced and gave the expected sequence.

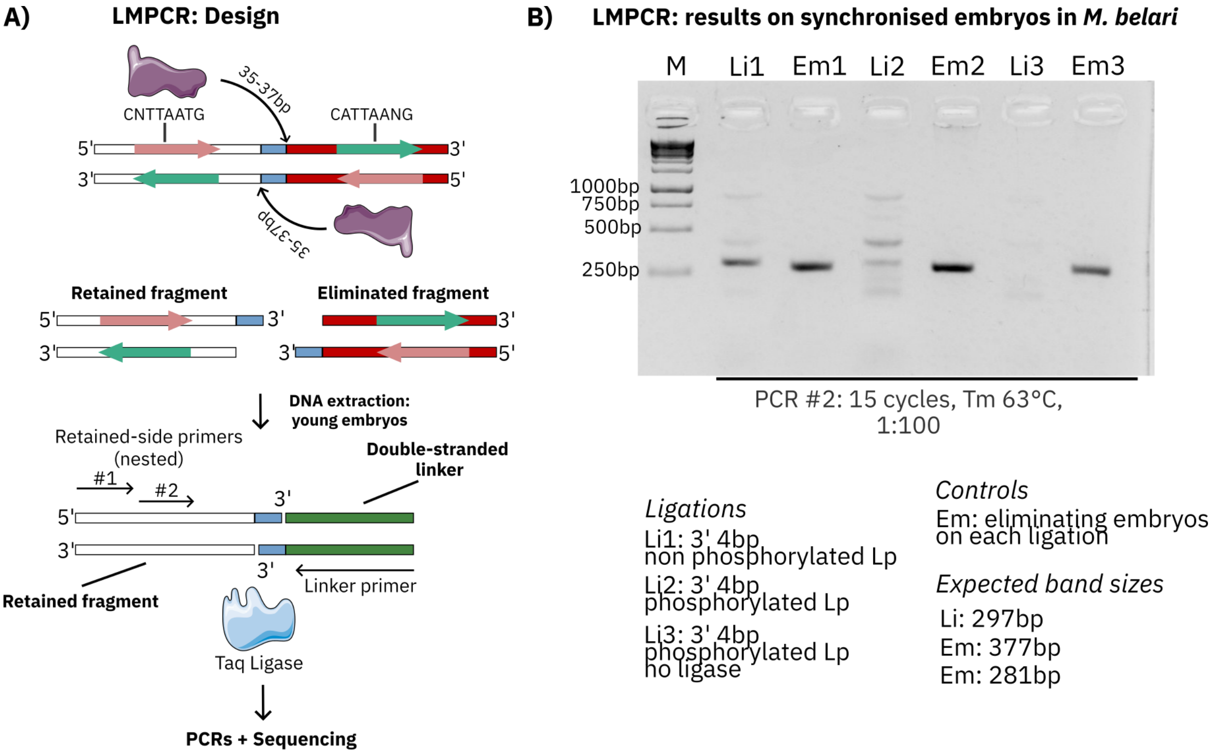

**Fig. S11: Ligation-Mediated PCR on synchronised embryos amplifies a 5bp 3’ intermediate.**

**A.** Design for probing the geometry of double-strand breaks (DSBs) induced during PDE. Above, the hypothesised 3’ overhangs generated during PDE are shown, based on bioinformatic results (see main text). One specific elimination junction was targeted for LMPCR. DNA extraction on populations of synchronised young embryos is performed, and the retained side of the targeted breakpoint is probed using a double-stranded linker. Taq ligase is introduced to ligate the linker to the PDE intermediate, and two nested PCRs are performed.

**B.** Three ligations were performed, all with Linker L, and its reverse-complement Lp (see Methods for sequences). Li1: probing the 3’-5bp overhang, using a Lp linker with no 5’ phosphorylation. Li2: same as Li1, but with a 5’-phosphorylated Lp. Note both Li1 and Li2 are expected to amplify (see Methods). Li3: Same as Li2, but with no Taq ligase. For each ligation, a first PCR was performed using primers ‘#1’ and ‘L’, followed by a nested PCR of a 1:100 dilution of the product of the first PCR, using primers ‘#2’ and ‘L’. In parallel, a PCR was performed with primers amplifying the eliminated side of the junction, with neo-telomeres added. This acts as a control that enough young embryos were obtained and is called ‘Em’. The gel shows the results of the nested PCR. M: size markers. Expected band sizes are provided below the gel. The Li1 and Li2 conditions amplify a band at the expected size, of 297 bp, with Li1 amplifying more specifically. The Li3 does not amplify, indicating the reaction is specific to Taq Ligase. Sanger sequencing of the Li1 product produced the expected sequence.

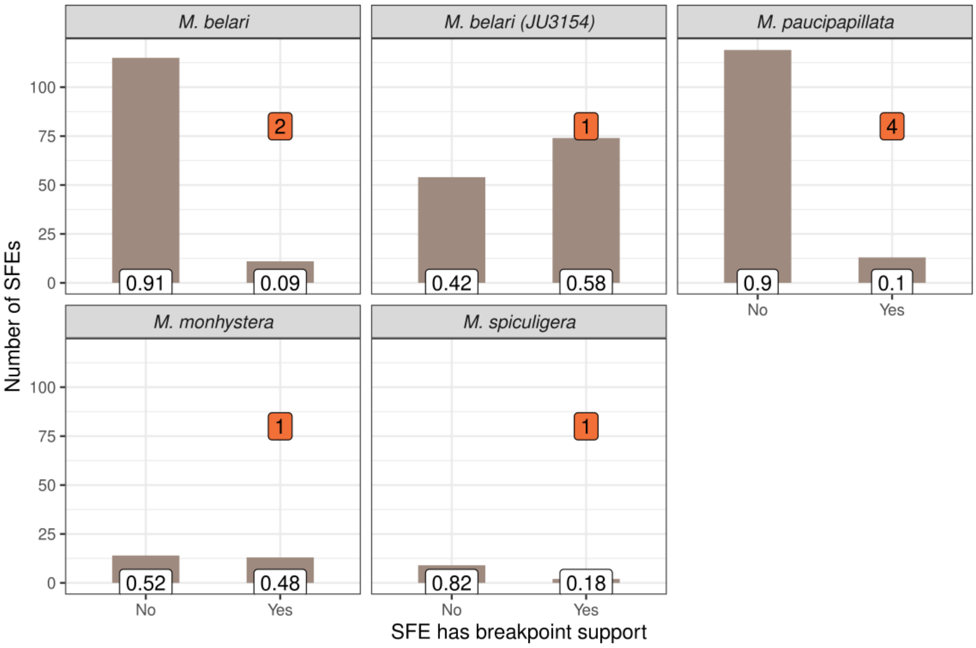

**Fig. S12: Embryo-enriched samples have a large fraction of eliminated copies of the consensus SFE with breakpoint support.**
For each species, the number of copies of the consensus SFE with no substitutions in the motifs, in the eliminated compartment is shown (y-axis), for copies with and without breakpoint support (x-axis). Text in white boxes is the relative fraction of the two count categories; text in orange boxes is the mean number of breakpoint-support reads for each category. Our two most embryo-enriched samples, *M. belari* JU3154 and *M. monhystera*, have the highest fraction of copies with breakpoint support.

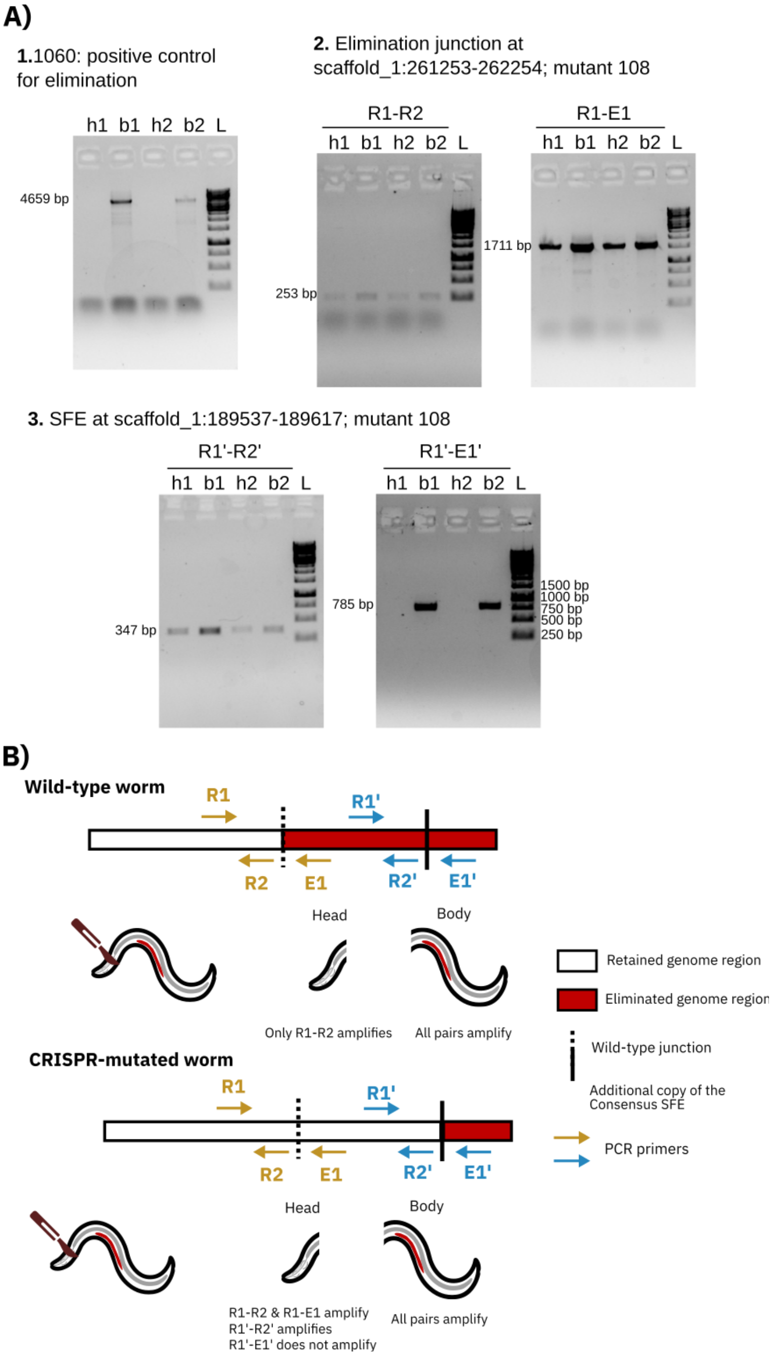

**Fig. S13: an additional copy of the consensus SFE becomes the new elimination junction in a CRISPR mutant.**

**A.** PCR gels showing a SFE located downstream of a mutated elimination junction is cleaved during PDE. The gel shows two worms that were each dissected into head and body: h1, head of worm 1, b1, body of worm 1, etc.. For each tissue (head or body), a PCR was performed on a control region known to eliminate (‘1060’, panel 1), on the elimination junction that was mutated in this line (panel 2), or on the SFE located ~72 kb away, in the eliminated compartment (panel 3). The control region amplifies only in the body, which contains the germline, but not the head, which contains somatic cells only - as expected. The elimination junction amplifies in the head, indicating it is no longer eliminated. The downstream SFE amplifies in the body only, indicating it is cleaved in these mutants. ‘L’ is the ladder, and numbers indicate the expected band sizes.

**B.** Summary scheme of the results in the CRISPR-mutated worm, where all pairs amplify in the body, but the primer pair R1’-E1’ does not amplify in the head.

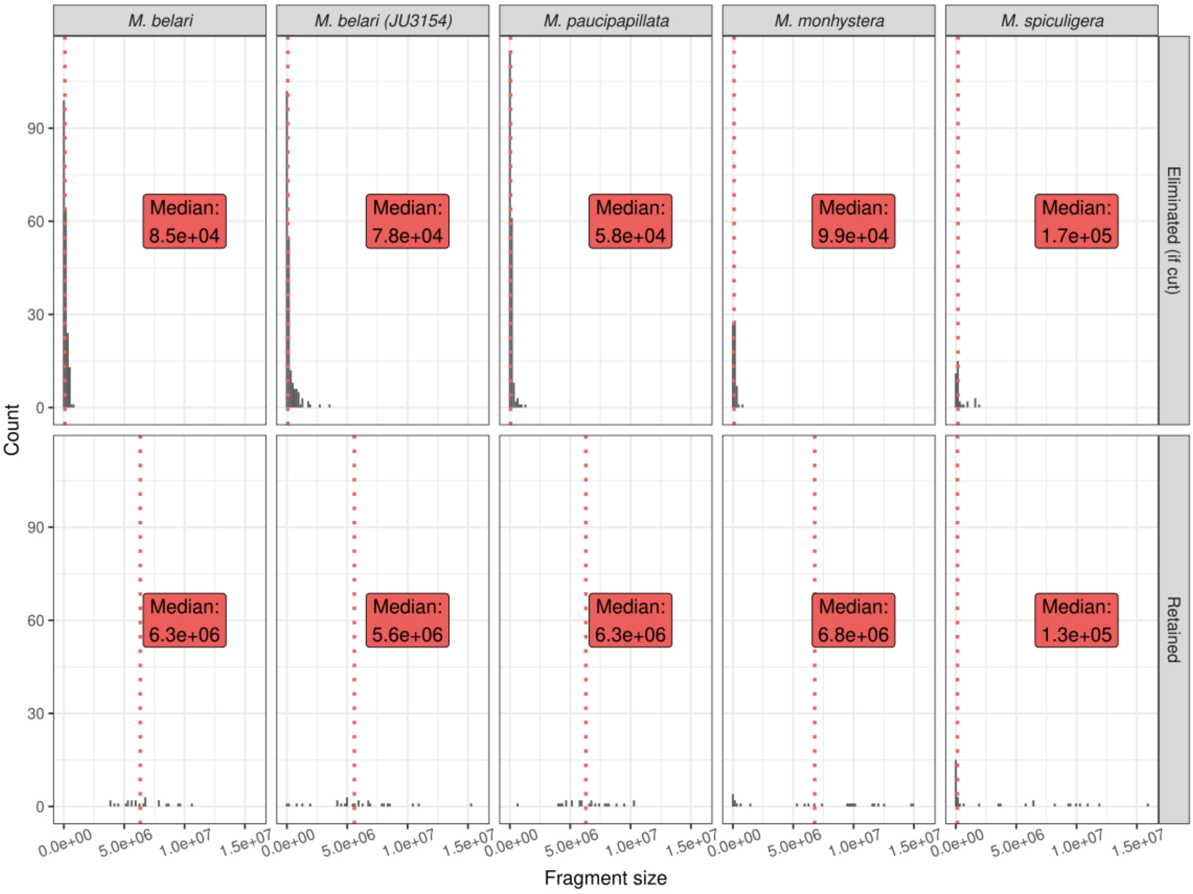

**Fig. S14: Distributions of eliminated and retained fragment sizes.**
As for Fig. 5D, for each species (vertical panels), histograms show the frequency (y-axis) of fragments at a given size (x-axis). The upper horizontal panels show the size distributions of eliminated fragments, assuming all perfect SFE copies are cleaved, and the lower horizontal panels show the size distributions for the retained fragments - i.e., the somatic chromosomes. Text in the red boxes show the median fragment size.

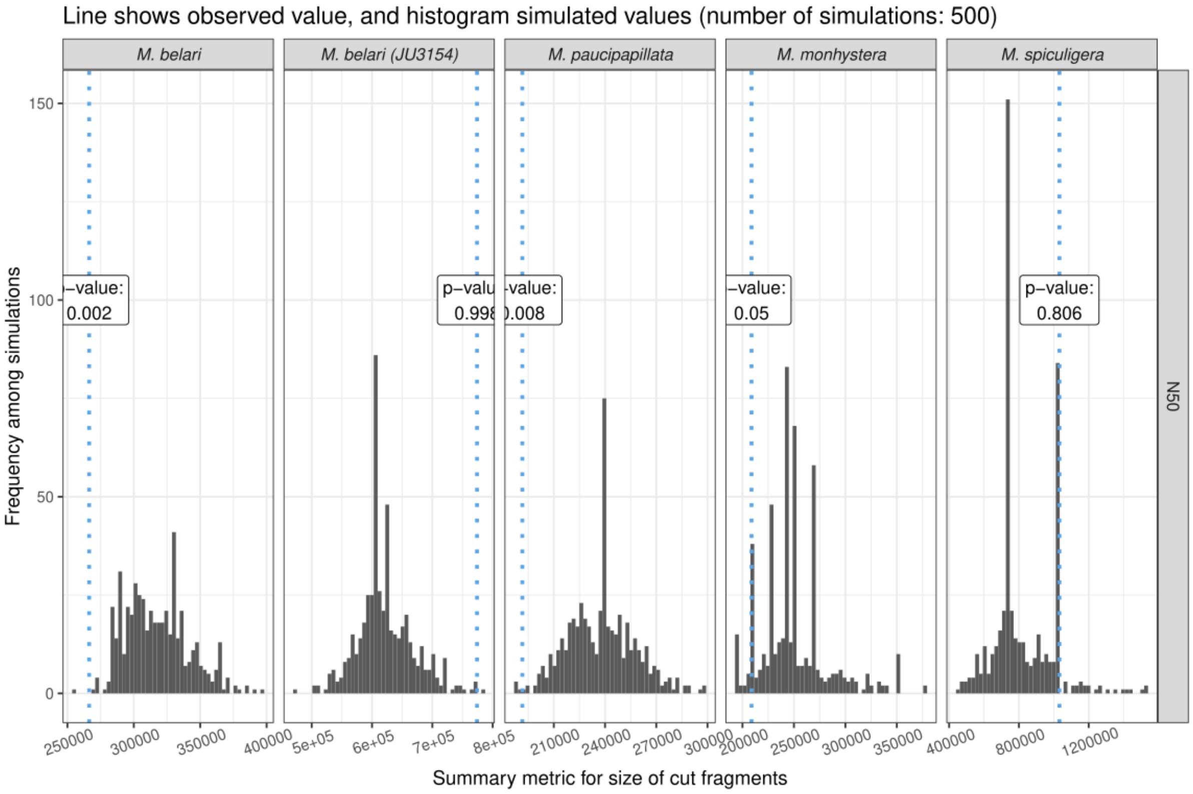

**Fig. S15: Testing for selection reducing the N50 of eliminated fragments.**
For each genome (vertical panels), we took all perfect copies of the consensus SFEs in the eliminated compartment, randomly reshuffled their locations inside the eliminated compartment, and measured the N50 of the size of the eliminated fragments, under the assumption that these copies are cleaved during PDE. The frequency histogram of the N50 values (x-axis) across 500 reshuffles is shown, with the observed N50 (i.e., without reshuffling) is shown as a vertical blue dotted line. Text in white boxes shows the p-value of the observed N50 compared to the cumulative density function of the simulated values. In three out of five genomes, the p-value is low (at or below 0.05), indicating the observed N50 is smaller than that expected at random; in the other two genomes, it is not, and the observed N50 in fact is on the high end of the values expected at random.

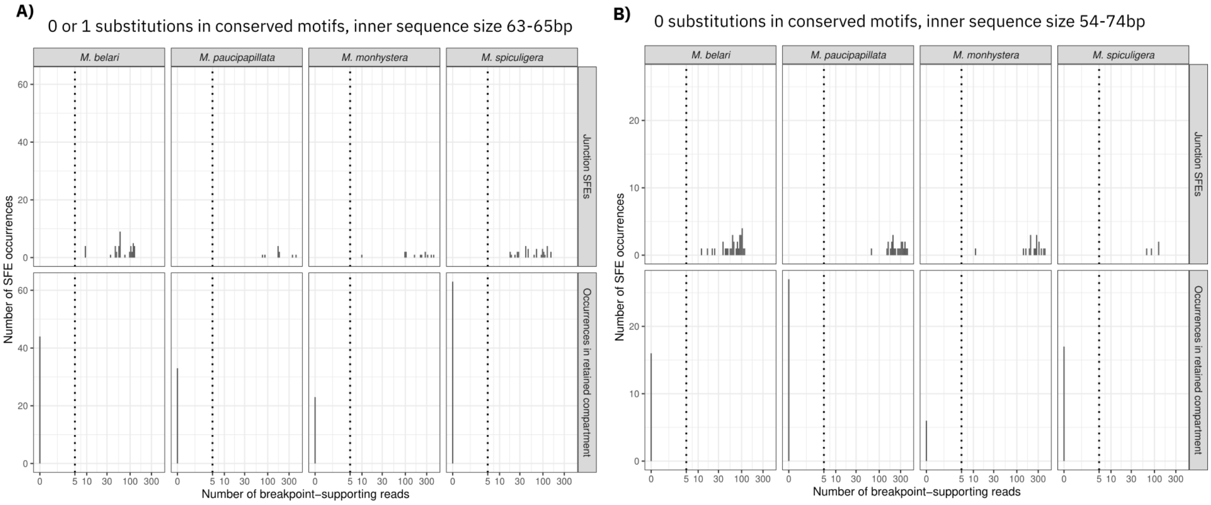

**Fig. S16: No breakpoint support for variant SFEs in the retained compartments.**

**A.** For each species, shown in vertical panels, the distribution of the number of SFEs (y-axis) based on the number of breakpoint-supporting reads they harboured (x-axis; measured using delfies) is shown. In the upper panels, all SFEs occurring at junctions were analysed, and in the lower panels, all SFEs occurring in the retained compartments and with a single substitution in one of the two conserved 8bp motifs. None of the latter had any breakpoint support. By contrast, all junction SFEs did have breakpoint support, all above 5 (dotted vertical line).

**B.** The same plot as in panel **A** is shown, but this time looking at all junction SFEs (upper panels) versus all SFEs occurring in the retained compartments with no substitutions in the two conserved 8bp motifs, but an inner sequence size in between the two motifs outside the standard range of 63-65bp, from 54bp to 74bp. Here also, none of these had any breakpoint support.

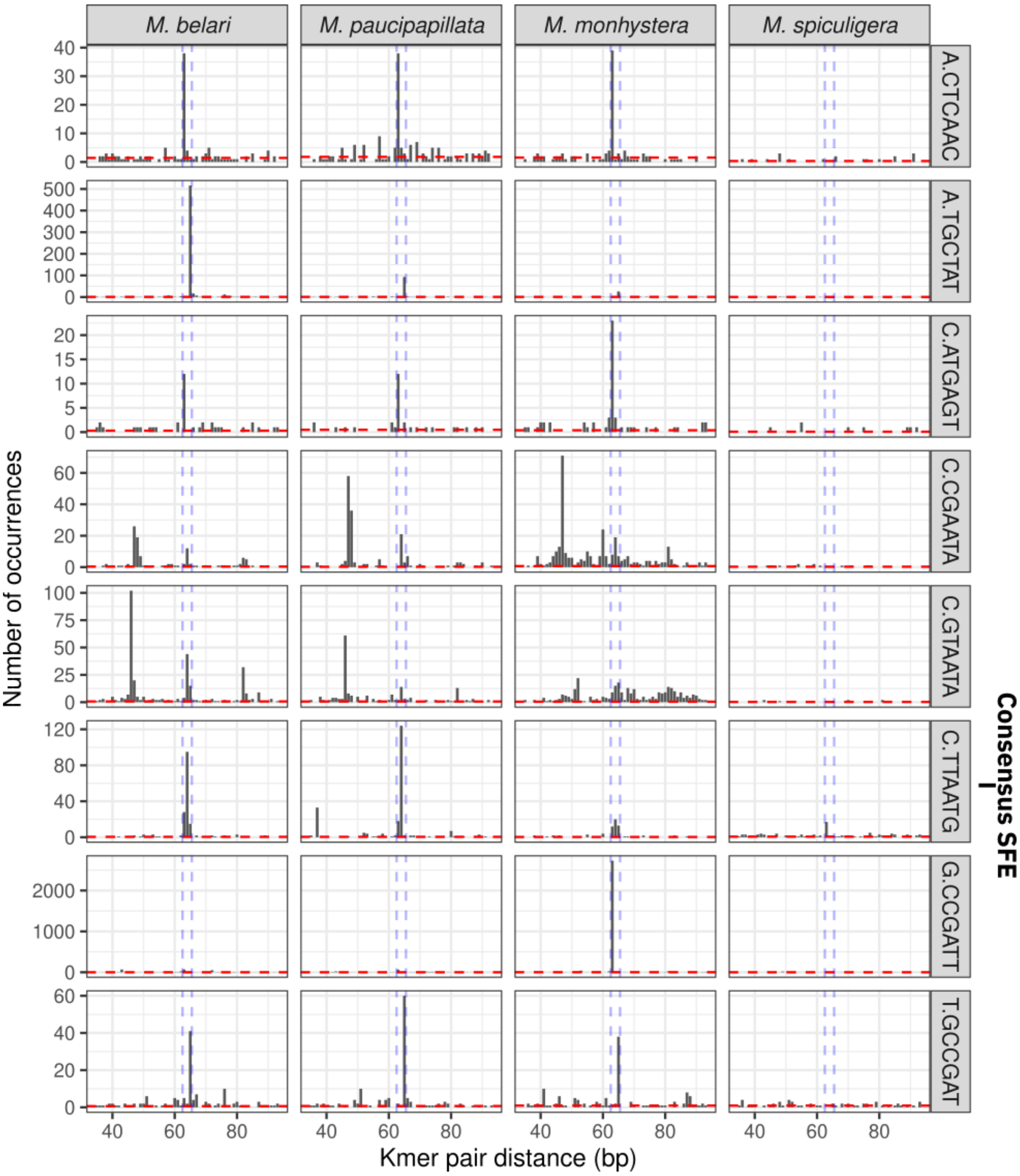

**Fig. S17: SFE-like 8-mer pair enrichment profiles.**
Each horizontal panel shows one pair of reverse-complementary 8-mers whose occurrence profile in genomes were similar to the consensus SFE in at least one of the four species. The consensus SFE itself is marked in one of the horizontal panels. Each of these panels is labelled by the one of the two degenerate 8-mers in the pair that was analysed; the other 8-mer in the pair is the reverse-complement sequence. Species are shown as vertical panels. Inside each panel, the number of occurrences of a given 8-mer pair (y-axis) for a given distance between the 8-mer pairs (x-axis is shown). Red dotted lines show the expected counts based on a random model (see Methods for definition), and blue dotted lines the 63-65 bp distance that is conserved in the consensus SFE. Besides the consensus SFE, a total of seven 8-mer pairs had enrichment profiles similar to the consensus SFE (see Methods for definition). However, only the consensus SFE was enriched in the 63-65 bp range across all four species.

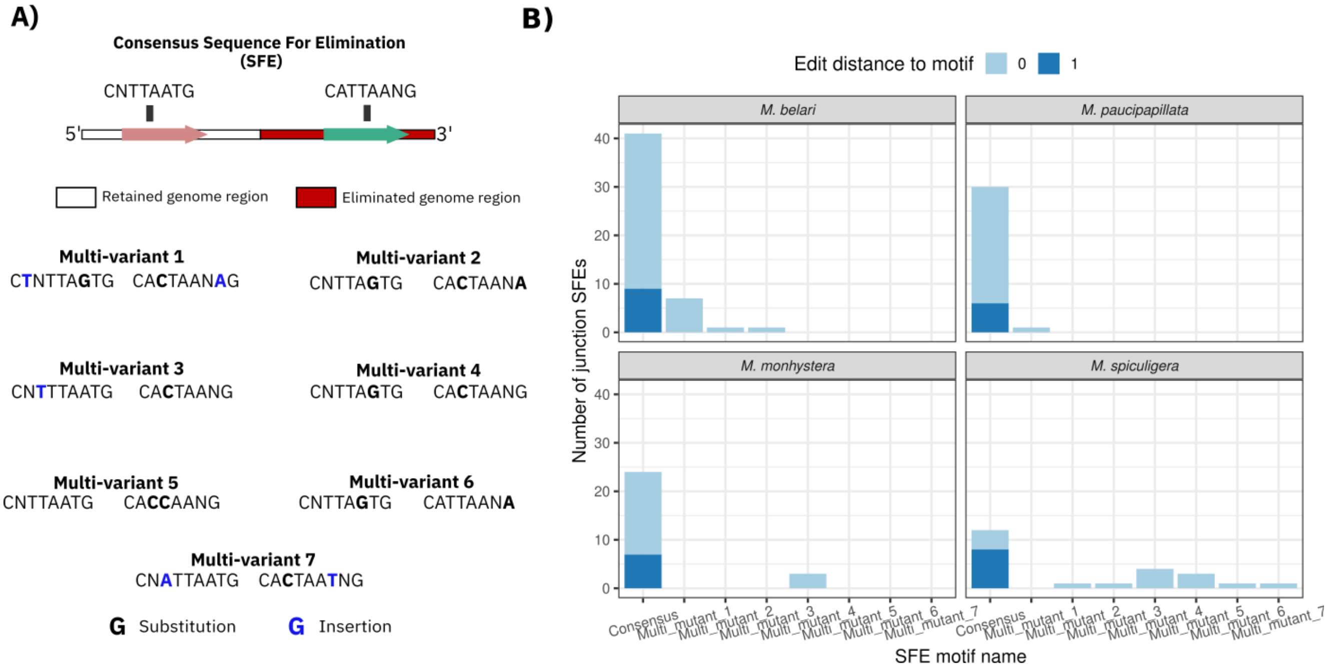

**Fig. S18: SFEs with multiple single-nucleotide variants found at elimination junctions.**

**A.** The *Mesorhabditis* consensus SFE is shown, with the two conserved 8 bp motifs. Below, all the consensus SFE-like patterns found at junctions with more than one single-nucleotide variant away from the consensus SFE are shown. We call these ‘Multi-variant’ SFEs. Substitutions away from the consensus SFE 8 bp motifs are shown in bold, and insertions in blue. The observed variations are all the ones shown in Fig. 3B. Variations largely occur as independent combinations: for example, the ‘A>G’ substitution in the retained-side motif can be found with (e.g. Multi-variant 1) and without (e.g. Multi-variant 3) the ‘T’ insertion in the retained-side motif. Similarly, ‘mirror’ variations between the retained-side and eliminated-side motif can also occur independently: for example, the ‘A>G’ substitution in the retained-side motif can occur with (e.g. Multi-variant 4) or without (e.g. Multi-variant 6) the ‘mirror’ ‘A>G’ substitution in the eliminated-side motif.

**B.** Occurrence patterns of the consensus SFE and the multi-variant SFEs. For each species, shown in panels, the number of junction SFEs (y-axis) matching either the consensus SFE or one of the multi-mutated SFEs (x-axis) is shown. Some multi-variant SFEs are specific to certain species, such as ‘Multi-variant 1’ for *M. belari* and *M. paucipapillata*, and ‘Multi-variants 4, 5, 6 and 7 for *M. spiculigera*.

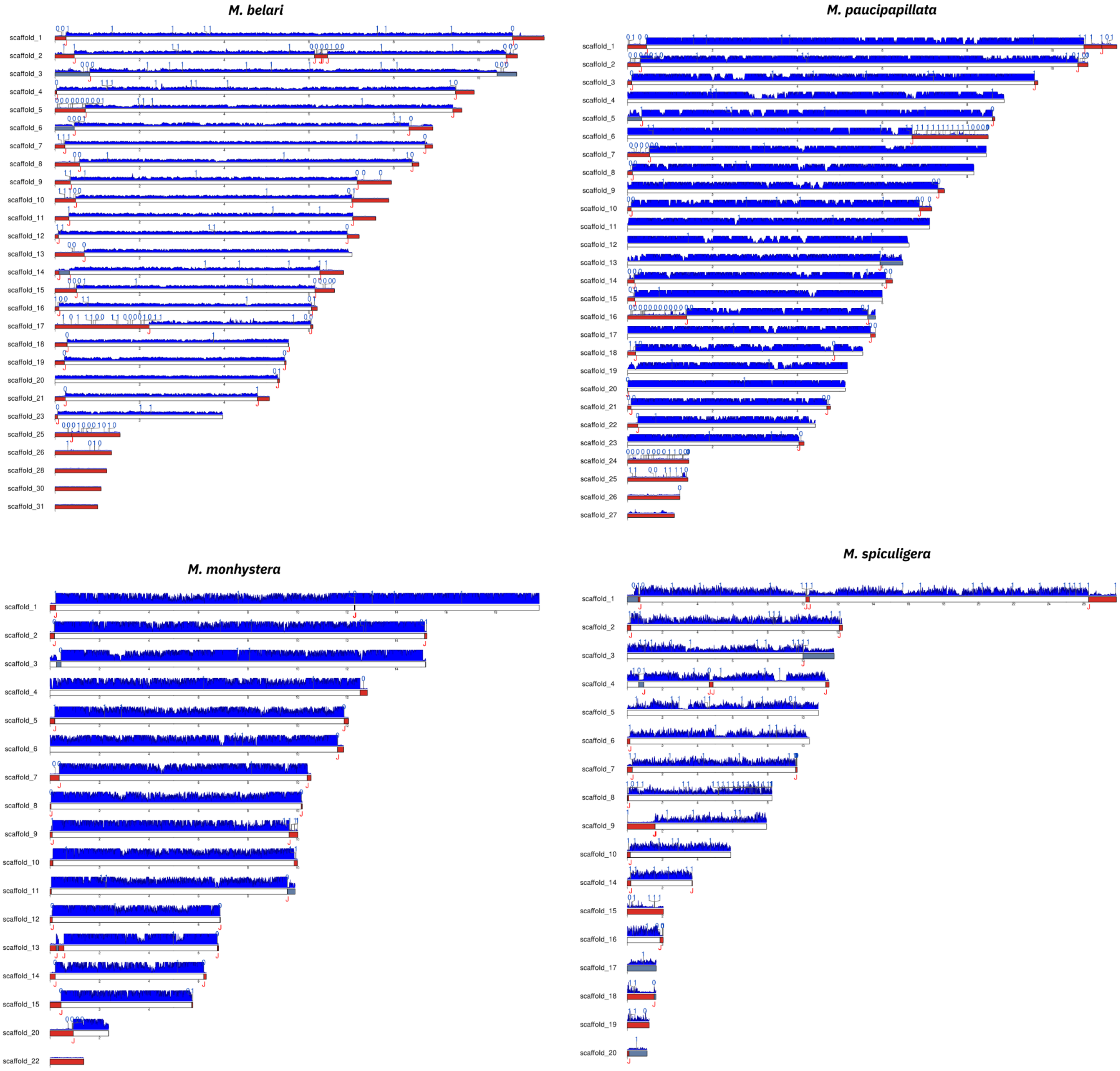

**Fig. S19: Illustration of SFE locations and genome classifications in the four species of this study.**
For each species’ genome, all assembled scaffolds with a size greater than 1 Mb are shown as rectangles. Blue lines above the scaffolds show coverage of aligned PacBio HiFi reads, binned in non-overlapping windows of 1 kb, normalised between 0 and 300 reads per genomic position. Only reads with a MAPQ >=20 and not marked as ‘DUP’, ‘SECONDARY’ or ‘SUPPLEMENTARY’ were used to compute coverage. Scaffolds are coloured by genome classification: white for retained, red for eliminated, grey for unclear (see Methods for details on genome classification). Junction SFEs are marked with a red ‘J’. Above the blue read coverage, blue numbers show the presence of consensus SFEs in genomes: a ‘0’ indicates the copy has no substitutions in either of its two conserved motifs, and a ‘1’ indicates it has one single-nucleotide substitution in one of its two conserved motifs.

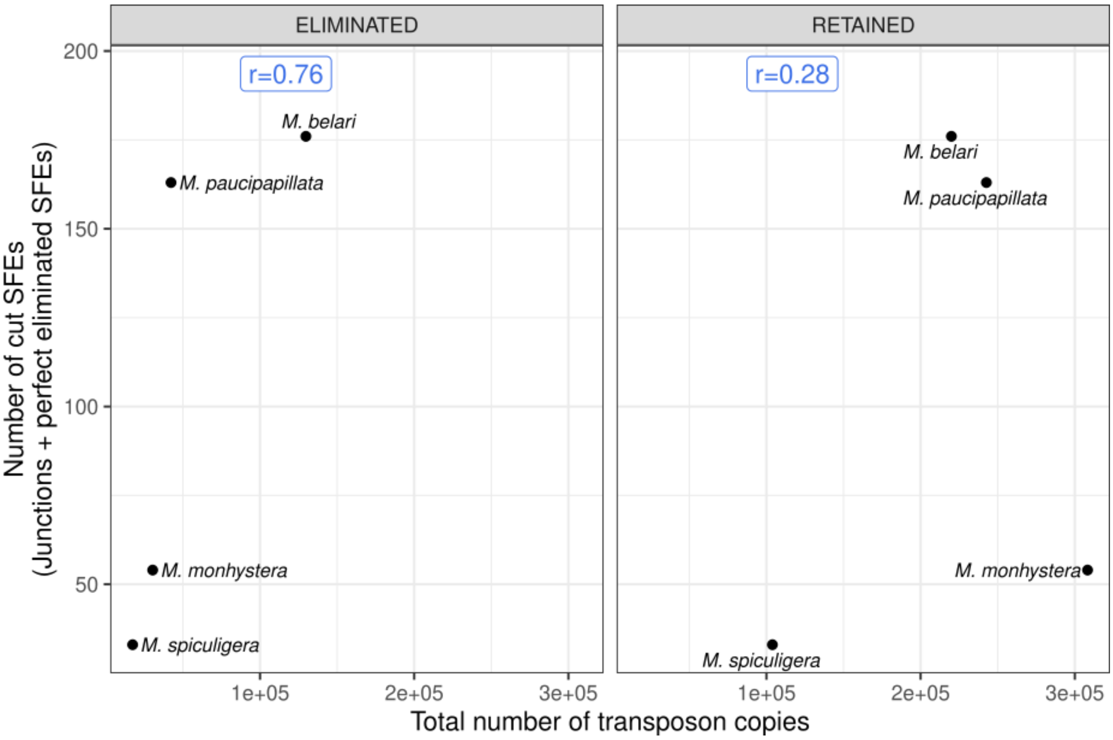

**Fig. S20: A putative link between the *Mesorhabtidis* SFE and transposable elements (TEs)**. For each of our four species, the total number of cleaved SFEs (y-axis) is plotted against the total number of transposable element copies (x-axis), either in the eliminated (left-hand panel) or retained (right-hand panel) genome compartments. The number of cleaved SFEs is genome-wide, as it includes elimination junctions and perfect consensus SFE copies in the eliminated compartment. The blue text shows the Pearson correlation coefficient between these two variables.

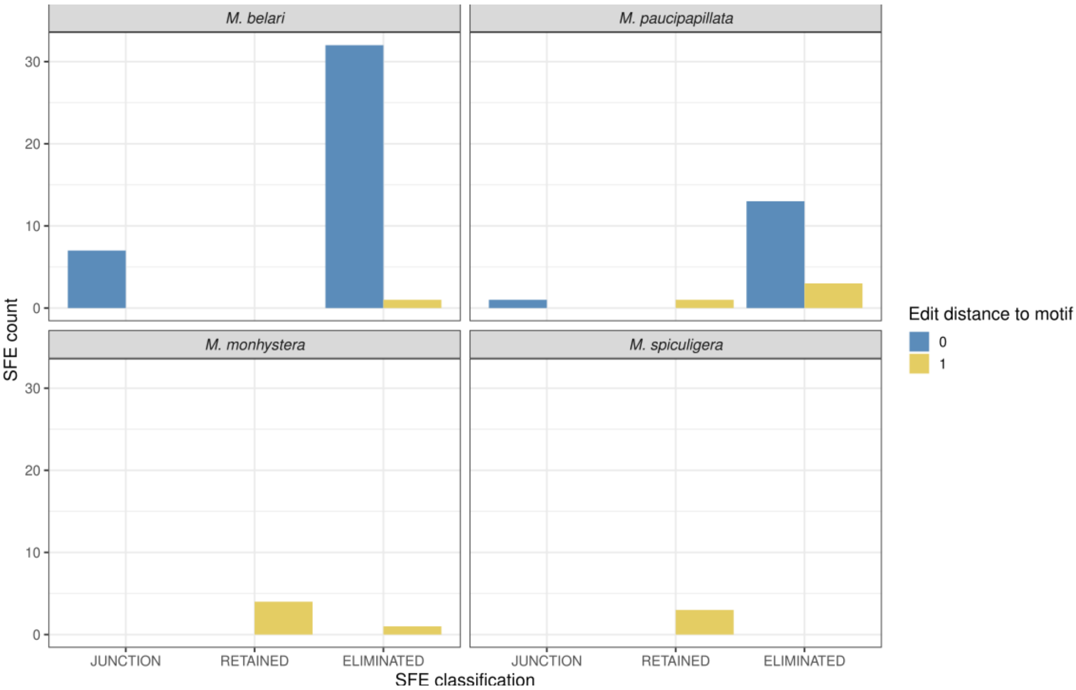

**Fig. S21: Occurrence patterns for Multi-variant SFE 1.**
For the definition of Multi-variant SFE 1, see Fig. S18. For each species, shown in panels, the number of occurrences of Multi-variant SFE 1 (y-axis) at elimination junctions or in the retained or eliminated compartments (x-axis) is shown. Occurrences are divided into perfect occurrences (blue; 0 sequence variations in the two 9 bp sequences) and occurrences with exactly one nucleotide substitution in one of the two 9 bp sequences. In *M. belari* and *M. paucipapillata*, where this motif is found at junctions, all other perfect occurrences are found in the eliminated compartment.

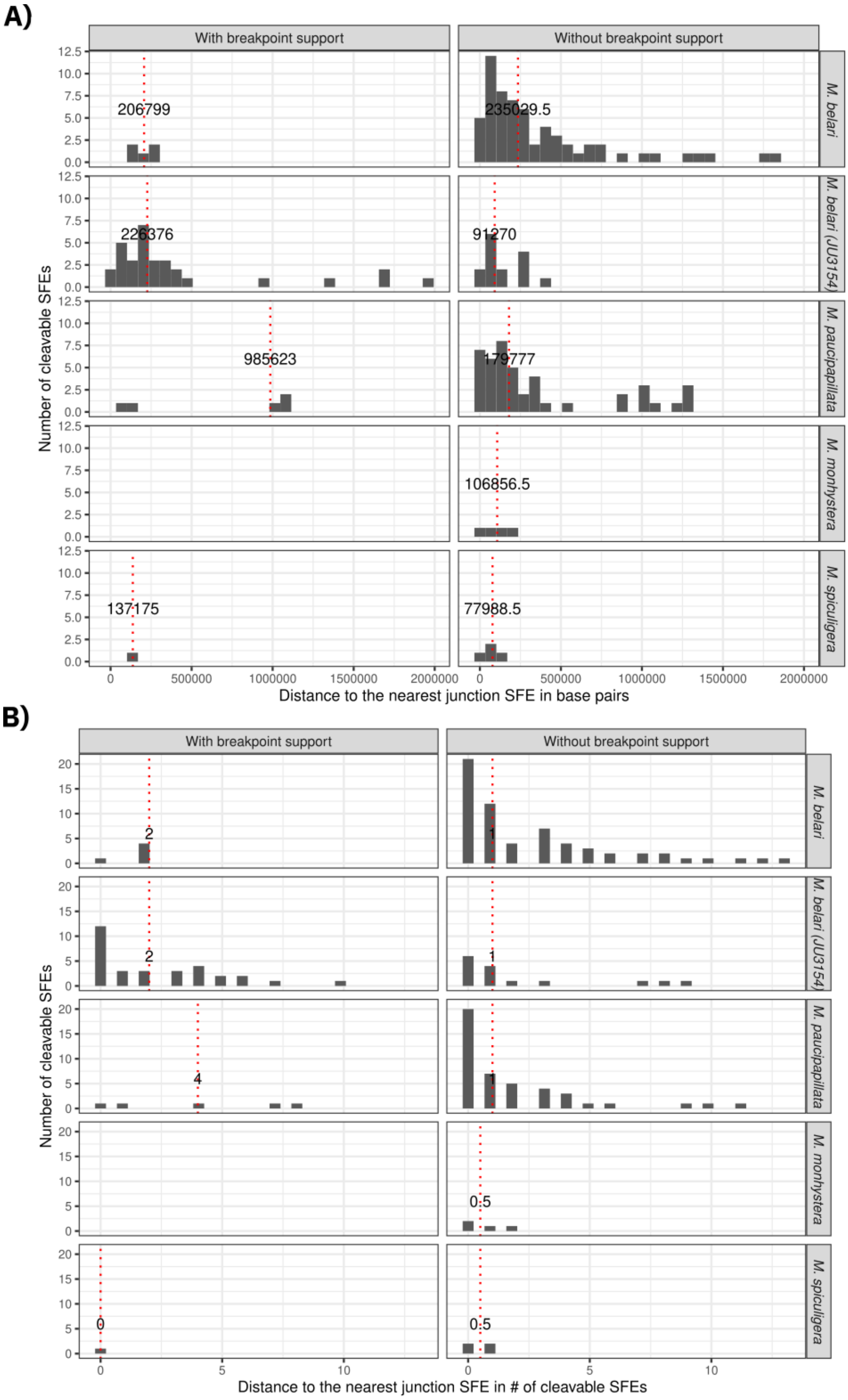

**Fig. S22: Distributions of distances between eliminated SFEs and junction SFEs.**
In both plots, for each genome (horizontal panels), cleavable SFEs (perfect consensus SFEs and perfect Multi-mutant SFE 1 occurrences; see Methods) with and without breakpoint support (vertical panels) were analysed. For each category, the number of cleavable SFEs (y-axis) against the distance to the nearest junction SFE (x-axis) is shown. In **A**, this distance is measured in bp, while in **B**, it is measured in the number of intervening cleavable SFEs. Dotted red lines, and the text, show the median value. In both cases, cleavable SFEs with and without breakpoint support are not differentially distributed in genomes. In some genomes, data points are sparse as most assembled eliminated fragments contain just one cleavable SFE.
